# Acetylcholinesterase inhibition restores rhythmic motor circuit activity in animal models of *KCNMA1*-linked dyskinesia

**DOI:** 10.64898/2026.12.01.770451

**Authors:** Abigail D. Wilson, Amanda M. Pocratsky, Henry Martin, Morgan Gridley, Yuyao Jiang, Nidhika Desai, Nell Simon-Batsford, Angelina Sanderson, Isaac Tolley, Hao Gao, Dimitri M. Kullmann, Robert M. Brownstone, James E.C. Jepson

**Author notes:** These authors contributed equally to this work (Abigail D. Wilson, Amanda M. Pocratsky).

## Abstract

Dystonia and chorea are common movement disorders defined by sustained or transient involuntary muscle contractions, and in the case of dystonia, co-contractions of antagonistic muscle groups. These debilitating disorders have been associated with altered excitability and synaptic plasticity in cortical and subcortical brain regions. However, the contribution of other motor networks to dystonia and chorea pathology remains unclear. Here we deploy fruit fly (*Drosophila*) and mouse models of paroxysmal non-kinesigenic dyskinesia type 3 (PNKD3), a neurological condition caused by BK potassium channel gain-of-function, to address this knowledge gap. PNKD3 is characterised by bouts of involuntary dystonic and choreiform movements that emerge early in childhood. Consistent with this early onset, we identified dysfunction of rhythmically active motor networks in PNKD3 *Drosophila* at the earliest stage of larval development. These networks reside in the ventral nerve cord (VNC), a domain functionally equivalent to the mammalian spinal cord. Correspondingly, in isolated spinal cords from PNKD3 mouse pups, we observe both dystonia-like synchronous excitation of antagonistic motor units, and chorea-like spontaneous activity, which occur independently of input from the brain. Using adult *Drosophila* as an in vivo drug screening platform, we find that acute inhibition of acetylcholinesterase rescues locomotor defects in PNKD3 adult *Drosophila*. Strikingly, acetylcholinesterase inhibition also restores rhythmic VNC and spinal motor circuit activity in PNKD3 *Drosophila* larvae and mouse pups respectively. Collectively, our findings link a paroxysmal form of dystonia and choreiform to intrinsic spinal circuit dysfunction, and suggest that enhancing spinal cholinergic tone through acetylcholinesterase inhibition can suppress dystonia- and chorea-like circuit-level phenotypes.

## INTRODUCTION

Paroxysmal dyskinesias (PxDs) are debilitating disorders characterized by episodes of involuntary movements, of which dystonia and chorea are the predominant subtypes (*1, 2*). Dystonia is characterised by sustained muscle contractions that may involve co-contractions of antagonistic muscle groups, while choreiform movements are rapid and irregular in nature. Mutations in several presynaptic proteins and ion channels have been shown to cause PxDs, suggesting that these disorders represent a synaptopathy/channelopathy in which involuntary movements arise from pathological changes in neurotransmitter release, synaptic plasticity, and/or neural excitability in motor circuits (*1*). Yet the core circuits that drive involuntary movements in PxDs remain ill-defined, limiting the development of pharmacological therapies.

One monogenic PxD, paroxysmal nonkinesigenic dyskinesia 3 (PNKD3), manifests as episodic involuntary dystonic or choreiform movements – up to hundreds per day – that are not triggered by other movements and are not associated with epileptiform activity detectable via electroencephalogram (*3–5*). This disorder arises from dominant gain-of-function mutations in *KCNMA1*, the gene encoding the pore-forming α-subunit of the Ca^2+^ and voltage-activated BK potassium channel (*3, 4, 6, 7*). BK channels are broadly expressed throughout metazoan nervous systems and influence neural excitability by modulating action potential shape, afterhyperpolarisation dynamics, and neurotransmitter release (*8, 9*). The first identified PNKD3 *KCNMA1* mutation was a D434G mis-sense allele, which increases BK channel Ca^2+^-sensitivity (*10–12*) and causes a variably expressive phenotype encompassing dystonic/choreiform movements, tonic-clonic and absence seizures, or both (*4*).

Recently, fruit fly (*Drosophila*) and mouse knock-in models harbouring the equivalent mutation in orthologous loci have been characterized, shedding light on how BK channel gain-of-function (BK GOF) impacts movement and neural circuit activity (*13–15*). Heterozygote *Kcnma1* D434G knock-in mice (PNKD3 mice) display impaired locomotion and increased intrinsic excitability of cerebellar and cortical neurons, attributed to accelerated action potential repolarisation (*13, 14*), while adult *Drosophila* heterozygous for the equivalent allele (*slo*^E366G/+^; PNKD3 *Drosophila*) similarly exhibit locomotor defects, altered limb kinematics, and repetitive movements (*15, 16*).

These data reveal a deeply conserved impact of BK GOF on movement, yet the patho-mechanisms underlying these effects remain poorly understood. Alterations in Purkinje cell development have been observed in PNKD3 mice (*13*), suggesting a neurodevelopmental component to PNKD3. Indeed, in PNKD3 *Drosophila*, we found that GOF BK channels act in neurons specifically during late neurodevelopment to disrupt adult-stage movement, and that BK GOF impairs synaptic maturation during this developmental window (*16*). These results are consistent with the neurodevelopmental morbidities observed in many people with PNKD3 (*6, 7*), and imply that effective treatments for PNKD3 may need to reverse aspects of an already dysfunctional nervous system rather than modulating BK channels directly. Indeed, amphetamines – which exhibit no known actions on BK channels – provide benefit for some people with PNKD3 (*6, 17*), but these are often limited and inconsistent, underscoring the need for more effective therapies (*3*).

Defining key motor circuits that drive dystonic and choreiform movements in PNKD3 and other involuntary movement disorders may aid this goal. As noted above, prior studies identified enhanced intrinsic cerebellar/cortical excitability in PNKD3 mice (*13, 14*), which could plausibly contribute to perturbed movement control and epileptic co-morbidities in people with PNKD3 (*3, 4*). However, dystonia and chorea are also associated with electrophysiological abnormalities outside of the brain. In particular, clinical studies have demonstrated reduced spinal reciprocal inhibition – a process that prevents co-contraction of antagonistic muscles – in people with dystonia and PxD (*18, 19*). Analogously, we found that PNKD3 model *Drosophila* larvae exhibit perturbed rhythmic activity of pre-motor circuits in the ventral nerve cord (VNC) (*15*), a neuropil region that functionally parallels the spinal cord. We also recently showed that spinal cord-specific deletion of the dystonia-linked gene *Tor1a* produces a dystonic-like phenotype and abnormal spinal circuit activity in mouse pups (*20*), emphasising its intrinsic role in movement organisation.

These studies suggest that intrinsic spinal circuit dysfunction may represent a key feature of some involuntary movement disorders, including PNKD3. To explore this possibility, we assessed motor circuit function and output in PNKD3 *Drosophila* and mice using calcium imaging, electrophysiology, and behavioural recordings. We identified early-onset disruption of rhythmic motor circuit activity in the spinal cord or spine-like regions in these diverse species, including dystonia- and chorea-like activity in isolated spinal cords of PNKD3 mouse pups. We then used an unbiased movement-based drug screen in *Drosophila* to identify compounds that could rescue these phenotypes. Through this method, we found that circuit dysfunction could be rescued in both *Drosophila* and mice via acute inhibition of acetylcholinesterase. Our dual-species approach not only sheds light on the pathophysiology of PNKD3, but validates an efficient strategy to identify new therapies for rare movement disorders.

## RESULTS

### PNKD3 *Drosophila* larvae exhibit altered rhythmogenic motor circuit activity immediately after embryogenesis

In *Drosophila* larvae, motor circuits within the VNC exhibit spontaneous ‘fictive’ rhythmic activity ex vivo, independently of brain input or sensory feedback (*21–23*). This activity is characterised by forward (posterior to anterior, fig. S1A) and backward (anterior to posterior) propagating waves, and fictive turns, defined by unilateral excitation of motoneuron dendrites in anterior VNC segments (fig. S1B). We previously showed that PNKD3 *Drosophila* larvae exhibit disruption of both peristaltic locomotion and fictive motor circuit activity at the 3^rd^ instar stage, the final stage of larval development (*15*). However, the developmental evolution of these defects have yet to be examined.

To study this, we visualized excitatory input to motoneuron dendrites in ex vivo brains and VNCs from 1^st^, 2^nd^, and 3^rd^ instar control and PNKD3 *Drosophila* larvae (Fig. 1A-B). Fictive motor circuit activity was perturbed in PNKD3 larvae as early as the 1^st^ instar stage (within 24 h of hatching), illustrated by the absence of fictive forward and backwards locomotion in PNKD3 1^st^ instar VNCs (Fig. 1C-D). This disruption persists throughout the 2^nd^ and 3^rd^ instar stages (Fig. 1E-H). Fictive turns, which were only robustly detected at the 3^rd^ instar stage, were also strongly suppressed in PNKD3 larvae (fig. S1C-E).

**Fig. 1.**
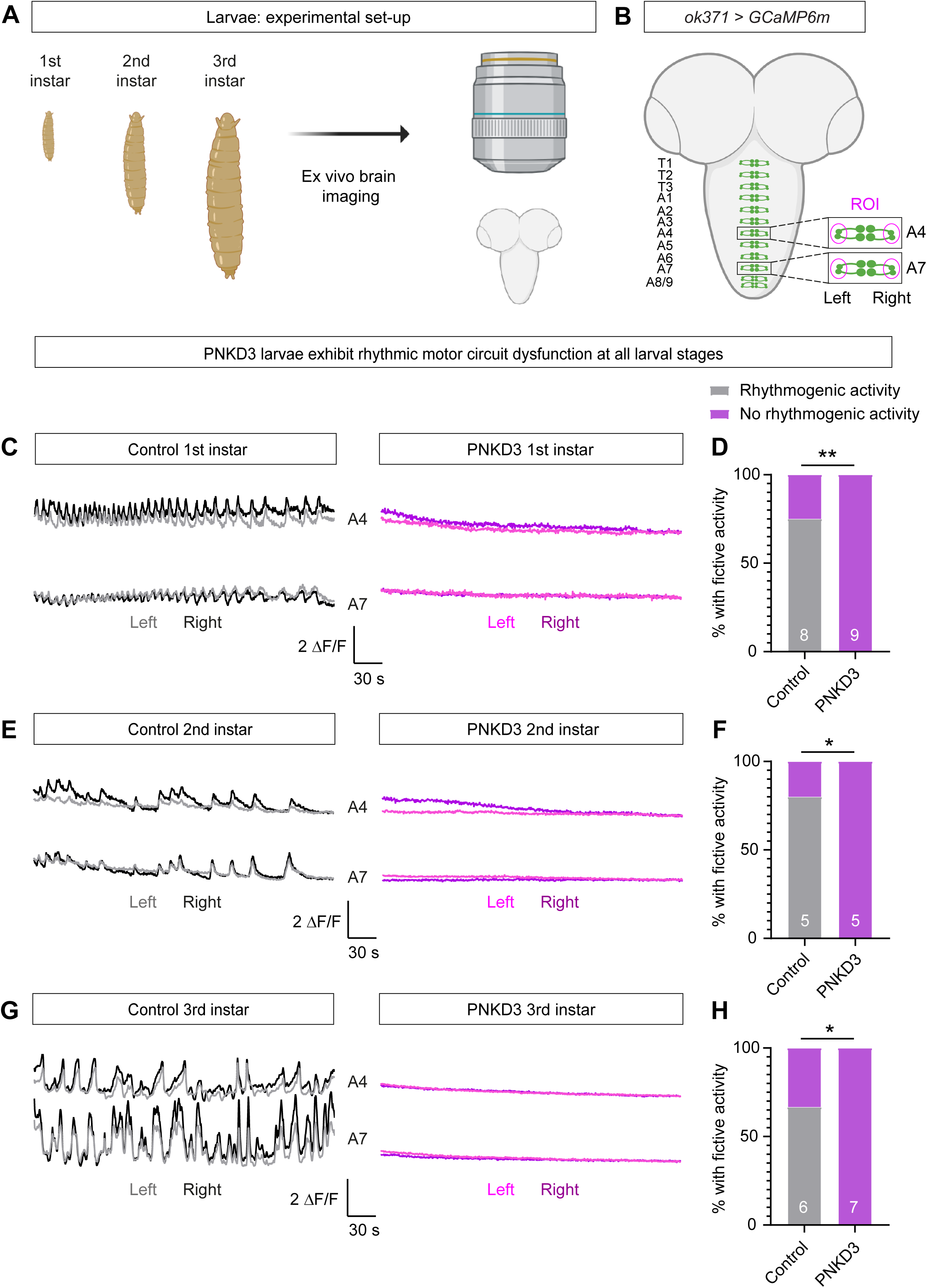
PNKD3 *Drosophila* larvae exhibit perturbed pre-motor activity from embryogenesis. **A-B.** Schematics illustrating the larval imaging protocol (A), and location of motoneuron cell bodies and dendritic clusters in the 3^rd^ instar larval *Drosophila* brain, labelled with GCaMP6m (*ok371 > GCaMP6m*), with regions of interest (ROIs) used for analysis (B). **C, E, G.** Representative traces showing fictive peristaltic waves between segments A4 and A7 in control or PNKD3 larvae at 1^st^ (C), 2^nd^ (E) or 3^rd^ (G) instar stage. **D, F, H.** Contingency figure showing % of ex vivo larval brains exhibiting (grey) or not exhibiting (purple) intrinsic rhythmic input to motoneuron dendrites, from control or PNKD3 larvae at 1^st^ (D), 2^nd^ (F) and 3^rd^ (H) instar stage. N values for each group are depicted. *p< 0.05, ** p< 0.005, Fisher’s exact test.

Correspondingly, peristaltic locomotion was perturbed in PNKD3 larvae at all larval stages, as shown by a significant decrease in the distance travelled during peristalsis from 2^nd^ instar stage onward (fig. S2A-C), and a significant decrease in the number of turns during locomotion from the 1^st^ instar stage onward (fig. S2D-F). Thus, BK GOF impairs rhythmic motor circuit activity in *Drosophila* from the earliest developmental stages.

### PNKD3 mouse pups have latent spinal cord circuit dysfunction

Given the early defects in VNC motor circuits in *Drosophila* larvae and the functional similarities between the insect VNC and the mammalian spinal cord (*24*), we next asked whether mammalian spinal cord circuits are affected by BK GOF mutations at early developmental stages.

To do so, we generated a knock-in mouse line harbouring the PNKD3-linked *KCNMA1* D434G mutation using CRISPR-Cas editing (Fig. 2A). Consistent with prior characterisations of independently generated mice harbouring the same *Kcnma1* allele (*13, 14*), heterozygous PNKD3 adult mice do not have an overt movement disorder in the home cage environment, but when challenged, signatures of motor dysfunction emerged. As compared to littermate controls, adult PNKD3 mice showed reduced locomotion in an open field (fig. S3A, B), decreased performance on an accelerating rotarod (fig. S3C-G), and a longer crossing time on an inclined balance beam (fig. S3H-I) that was not attributed to increased foot slips (fig. S3J). Together, these data confirm the phenotypic validity of the PNKD3 mouse model at the adult stage.

**Fig. 2.**
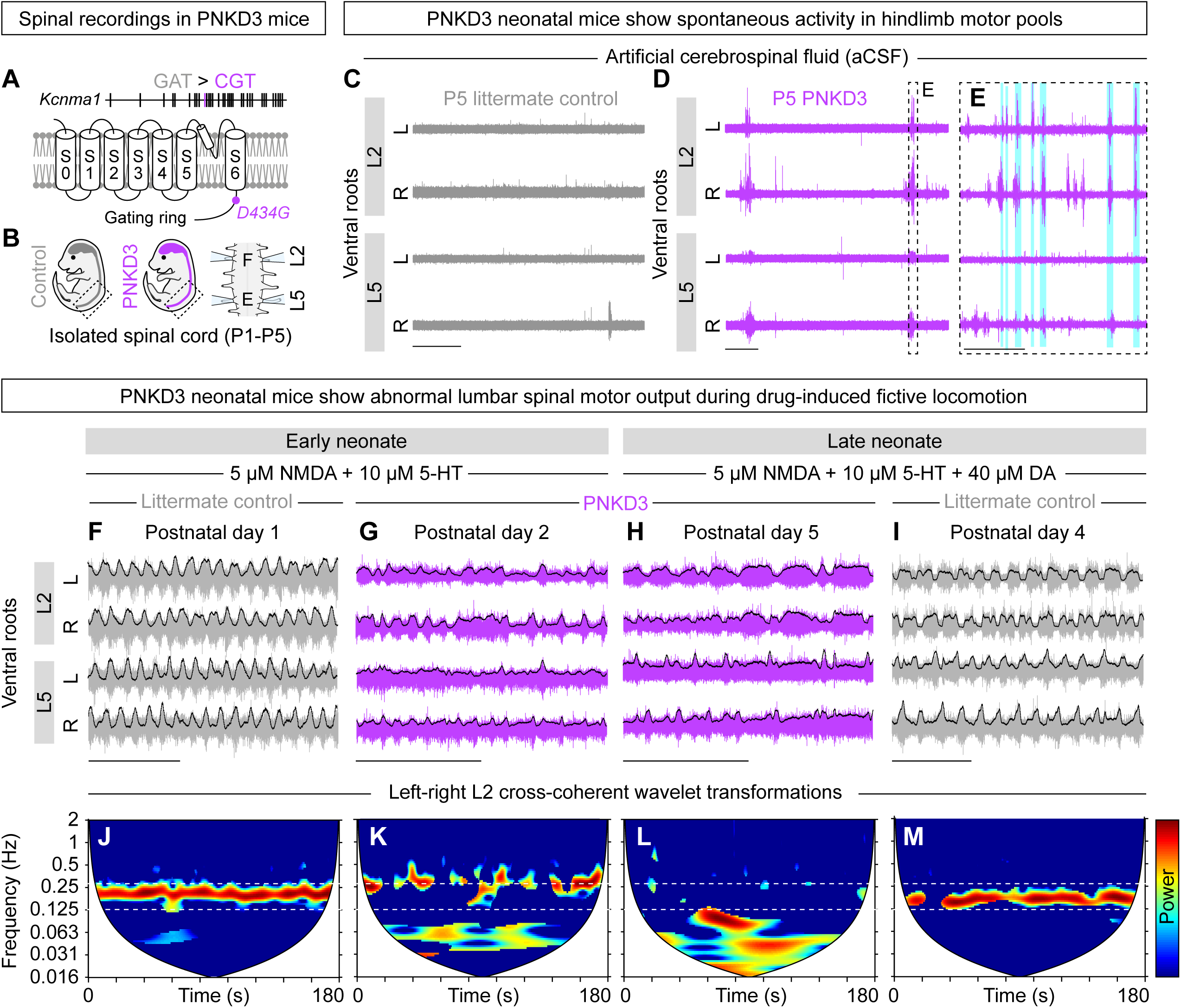
PNKD3 neonatal mice show abnormal spinal motor output at the level of the lumbar enlargement. **A**. Schematic illustrating the D434G point mutation in the *Kcnma1* murine allele. **B**. Schematic illustrating the *ex vivo* spinal cord preparation. Spinal cords were harvested from littermate control (*Kcnma1*^wt/wt^) and PNKD3 (*Kcnma1*^D434G/wt^) neonatal mice aged postnatal day 1-5 (P1-P5). Extracellular suction electrodes were attached to left-right L2 (flexor-related, F) and left-right L5 (extensor-related, E) lumbar ventral roots. **C-E**. Raw electroneurogram (ENG) signal recorded during perfusion of normal artificial cerebrospinal fluid (aCSF) in late neonatal mice. ENG traces from top-down: left L2, right L2, left L5, right L5. **E**: expanded view of signal shown in **D**. Cyan: periods of synchronised activity across root pairs. **F-I**. Drug-induced fictive locomotion in littermate controls and PNKD3 neonatal mice across early (P1-P3) to late (P4-P5) neonatal stages. Raw ENG data shown with linear envelopes overlaid to visualise burst onset and offset. **J-M**. Cross-coherent wavelet transformation plots of the corresponding ENG signal shown in the row above. A portion of the full 180 seconds is shown in **F-I** to better visualise bursting. Scale bars: 30 s (**C-D, F-I**), 1 s (**E**).

To test for signatures of early-onset spinal cord dysfunction, we isolated spinal cords from postnatal day 1-5 (P1-P5) pups, attached extracellular electrodes to bilateral rostral (L1/L2) flexor-dominant and caudal (L4/L5) extensor-dominant ventral root pairs, and recorded the neural activity of these hindlimb motor pools (Fig. 2B). We first tested for evidence of spontaneous activity when spinal cords were continuously perfused with artificial cerebrospinal fluid (Fig. 2C-E). While there was little to no spontaneous bursting in littermate controls (Fig. 2C), spinal cords from PNKD3 mice were spontaneously active, with coincident bursting observed between all four roots recorded (Fig. 2D-E). This finding suggests that spinal cord neurons and/or circuits in PNKD3 mouse pups have increased excitability.

We therefore screened for changes in excitability at the spinal circuit level. If the spontaneous activity was due to motor neuron hyperexcitability, we might expect changes to monosynaptic reflexes. The lack of detectable differences between littermate controls and PNKD3 mice across multiple parameters (fig. S4A-R) suggests that spinal circuit dysfunction, rather than hyperexcitability of motor neurons, was involved in the spontaneous activity.

We investigated these circuits by eliciting fictive locomotor activity through application of neurotransmitters (serotonin and NMDA in early neonates at P1-2; serotonin, NMDA, and dopamine in later neonates at P3-5) (*25*) (Fig. 2F-I). In both early (Fig. 2F) and late stage neonatal (Fig. 2I) control mice, stable left-right and flexor-extensor alternation was produced. However, in PNKD3 mouse pups, pattern and rhythm instability was observed (Fig. 2G, H; fig. S5A). The rhythm dysfunction is indicated by a weakening of burst frequencies observed over time, as seen using cross-coherent wavelet analysis of the bilateral L2 (flexor) activity (Fig. 2J-M).

Since abnormal movements are often manifested by disorganised muscle contractions (intra-limb flexor-extensor and inter-limb left-right), we studied phase relationships of ventral root activity in PNKD3 mice, focussing on the rhythmogenic hub for lumbar spinal motor output: bilateral L2 (flexor) activity (*26*). Consistent with the variable penetrance of the D434G allele in humans (*4*), we found that ∼2/3 of PNKD3 mouse spinal cords had abnormal flexor-related activity (Fig. 3A). We defined this population of PNKD3 mice as ‘emergent’ and the genotype-confirmed PNKD3-positive cohort that was otherwise indistinguishable from littermate controls as ‘silent’ (see methods for details, and fig. S5B-S for bursting observed across all root pairs of emergent PNKD3 mice). We use these terms to distinguish from the more commonly used ‘manifesting vs non-manifesting’, or ‘penetrant vs non-penetrant’, as we recognise that we are studying these circuits at a specific period of time in a model of a disorder that is not constant over time. As such, it is possible that the ‘silent’ cords could have been ‘emergent’ (and classified as ‘manifesting’ or ‘penetrant’) at another time.

**Fig 3.**
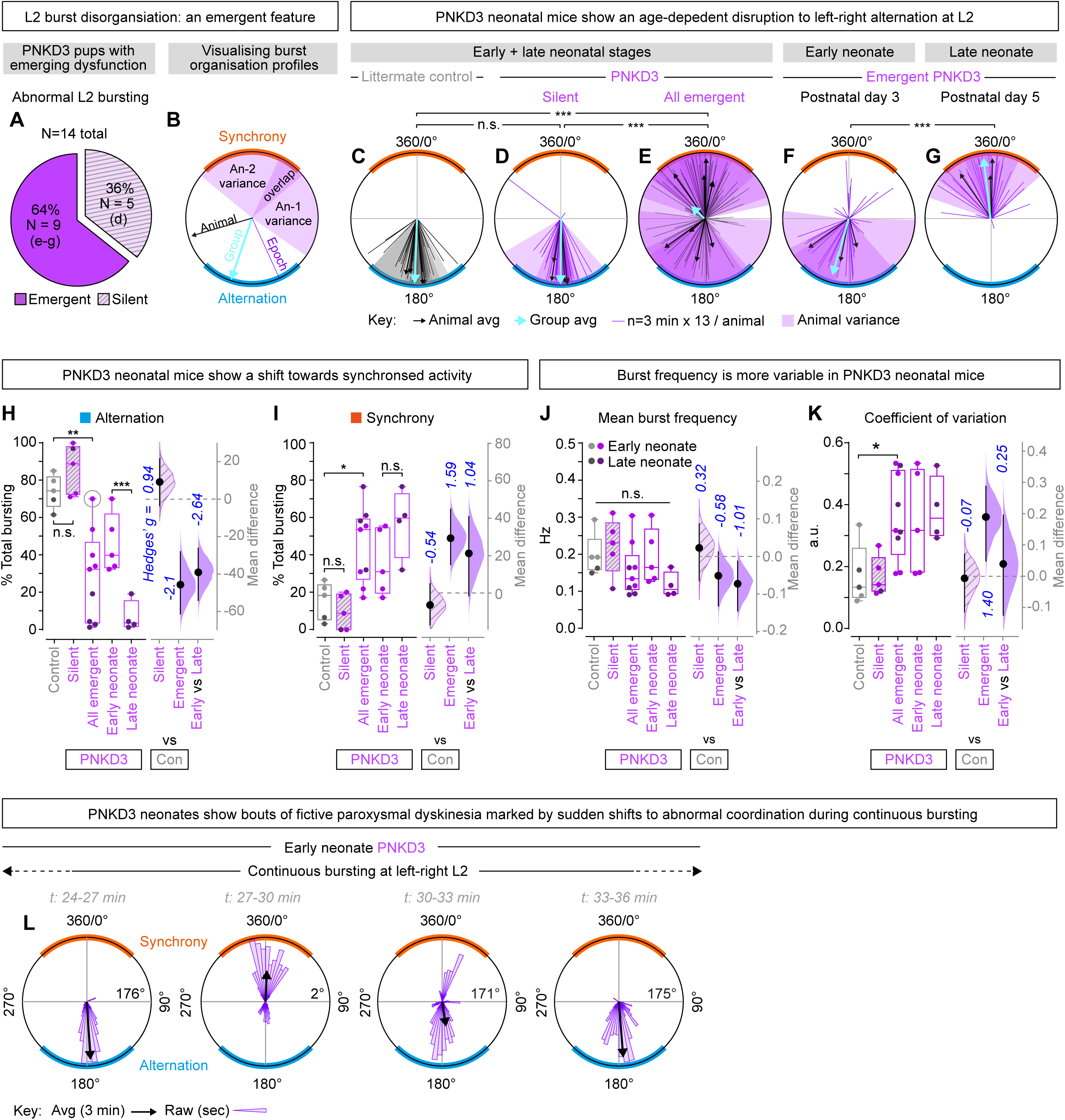
PNKD3 neonatal mice show an age-dependent worsening of L2 burst coordination. **A**. % PNKD3 with abnormal bursting. **B**. Data visualization. Perimeter/coordination profiles are as follows. Blue: alternation (135°-180°-225°), orange: synchrony (315°-360°/0°-45°), Cyan arrow: group mean, arrow length: r-value (0.0-1.0), black arrow: individual mean, shaded regions: individual variance, black/magenta line: mean phase/3 min. **C-E**. Phase comparisons. (**C** vs **D**) Control (N = 5 mice, 60 total observations [180 min]; phase: 183.3 ± 7.9°, r = 0.99) vs PNKD3 silent (N = 5 mice, 61 observations [183 min]; phase: 180.5 ± 8.9°, r = 0.99), U^2^ = 0.131, 0.2<p<0.1, Watson’s U^2^ non-parametric test. (**C** vs **E**) Control vs PNKD3 emergent (N = 9 mice, 97 observations [291 mins]; phase: 313.8 ± 94.6°, r = 0.26), U^2^ = 1.684, ***p<0.001. (**D** vs **E**) Silent vs emergent, U^2^ = 1.800, p<0.001. **F, G**. Across-age comparisons. P3 (N = 3 mice, 32 observations [96 mins]; phase: 196.2 ± 29.0°, r = 0.88) vs P5 (N = 3 mice, 33 observations [99 mins]; phase: 353.0 ± 20.7°, r = 0.94), U^2^ = 0.863, ***p<0.001. **H**. %Total bursting-alternation. Control (74.1 ± 9.1%) vs silent (86.0 ± 13.4%), p = 0.74. Control vs emergent (28.6 ± 24.0%), **p = 0.0004. Emergent - early (46.0 ± 15.9%) vs late (6.9 ± 8.3%), *p = 0.0105. One-way ANOVA, Sidak multiple comparisons. Grey circle: animal with >70% in bout-1. Bout-2 showed 1.5% (also see fig. S6E). **I**. %Total-synchrony. Control (15.3 ± 10.1%) vs silent (9.4 ± 9.6%), p = 0.97. Control vs emergent (45.2 ± 20.3%), *p = 0.015. Emergent - early (35.8 ± 17.8%) vs late (57.0 ± 18.5%), p = 0.25. **J**. Mean frequency. Control (0.22 ± 0.08 Hz), p = 0.97. Control vs emergent (0.16 ± 0.07 Hz), p = 0.73. Emergent - early (0.19 ± 0.08 Hz) vs late (0.12 ± 0.03 Hz), p = 0.35. One-way ANOVA with Sidak multiple comparisons. **K**. Coefficient of variation. Control (0.17 ± 0.10 a.u.) vs silent (0.16 ± 0.06 a.u.), p > 0.99. Control vs emergent (0.36 ± 0.14 a.u.), *p = 0.049. Emergent - early (0.34 ± 0.14 a.u.) vs late (0.38 ± 0.11 a.u.), p = 0.98. One-way ANOVA with Sidak multiple comparisons. Hedges’ g-values are also denoted in panels H-K. **L**. Episodic shifts in burst coordination (also see fig. S6). Group data shown as box-whisker plots with individual data overlaid. Mean differences are visualised using Gardner-Altman estimation plots showing the effect size from a sampling distribution, 95% confidence interval, and mean obtained with bootstrapping.

To analyse these data further we constructed phase plots (Fig. 3B), finding that littermate controls (Fig. 3C) and silent PNKD3 neonatal mice (Fig. 3D) had normal left-right alternating activity at the flexor-related hindlimb motor pool. On the other hand, emergent PNKD3 neonatal mice showed phasic dispersion marked by a distribution of phase relationships (Fig. 3E).

We noted a potential neurodevelopmental component to burst disorganization. At postnatal day 3, alternating activity predominates (mean phase: 196° ± 29°, r = 0.88), but there is imprecision in the expression of alternating activity across each animal as revealed by increased intra-animal variance (shaded insets) and deceased r-values (length of the vectors) (Fig. 3F, I-K). At postnatal day 5, there is a shift to synchronous-like activity (Fig. 3G, I-K; mean phase: 353° ± 21°, r = 0.94). Together, these data suggest that, similarly to PNDK3 *Drosophila*, PNKD3 neonatal mice show altered rhythmic spinal motor output at early developmental stages.

### Spinal cord circuits in PNKD3 mouse pups exhibit signatures of paroxysmal dystonic and choreiform activity

In people with PNKD3, functional normalcy is interrupted by episodes of involuntary movements, of which there is a spectrum (e.g. choreiform, dystonia, tremor). Using data collected from prolonged continuous recordings (∼ 40 mins), we set out to determine whether dysfunctional activity arising from intrinsic spinal cord circuits recapitulates this clinical feature of human PNKD3. To do this, we first classified bursting into 3 profiles: typical alternation, atypical synchrony, or phase shift (the latter plotted separately for clarity; fig. S5B-W). Then, we divided the ∼36-39 mins of continuous bursting into 3 min bins, extracted the phase relationships therein, classified the corresponding burst profile, and plotted the resultant data to visualize the nature of spinal cord motor output.

Similarly to the mean phase relationship (Fig. 3C-D), alternation was the predominant bursting profile observed over time in littermate controls and silent PNKD3 mouse pups (Fig. 3H-I) with no differences detected between these groups. Conversely, the emergent PNKD3 cohort showed a significant decrease in the amount of left-right alternation and an increase in synchronous-like activity, with the suggestion of an age-dependent enhancement of this shift (fig. S5B-X).

We next plotted the continuous phase data over time and screened for sudden shifts in burst coordination as an in vitro proxy for in vivo paroxysmal dyskinesia. This analysis revealed episodic changes in burst coordination, wherein rhythmic right-left bursting of flexor-related motor pools sporadically shifted between typical alternation and abnormal synchrony (Fig. 3M). These episodic shifts occurred in multiple PNKD3 neonates and at other root pairs (fig. S6F-G).

Beyond putative paroxysms, we found several distinct abnormal bursting profiles (fig. S6A-G). For example, we observed neural activity that we classified as ‘continuously disorganised’: bursting was consistently irregular and unpredictable throughout the recording session, a biosignature that may be consistent with chorea (fig. S6C-D). In other emergent PNKD3 neonatal mice, we observed bursting that was consistently synchronised over time, a bursting profile we previously observed in a phenotypically penetrant mouse model of dystonia (fig. S6E) (*20*). While there were clear abnormalities in the phasing of bursting, the overall mean frequency was similar between PNKD3 mice and littermate controls (Fig. 3L). However, the coefficient of variation of the burst frequency was greater in PNKD3 mice, suggesting instability in the rhythm due to the emergence of additional, lower frequency activity (Fig. 3K,L).

Together, these data indicate that there is spinal cord circuit dysfunction in PNKD3 neonatal mice, and suggest that this assay could be used to identify therapeutic interventions.

### Pharmacological suppression of motor defects in adult PNKD3 *Drosophila*

*Drosophila* has previously been used as a screening tool to identify putative therapies for neurodevelopmental disorders (*27–29*). To similarly identify pharmacological suppressors of motor circuit dysfunction in PNKD3 flies, we took advantage of the severe motor defects observed in this background (*15*) and the ability to perform large-scale measurements of adult *Drosophila* motor activity using the *Drosophila* Activity Monitor (DAM), a high-throughput automated system that quantifies infra-red beam crosses made as flies traverse a glass tube (*30*).

We screened for compounds that could acutely and specifically enhance locomotor capacity in PNKD3 flies. To enable these studies at pace, the *slo*^E366G^ allele (*15*) was placed in trans with the TM6B balancer chromosome to generate a stable heterozygous stock. Females from this line were fed fly food containing a control vehicle (DMSO), or one of 370 FDA-approved drugs dissolved in DMSO, for two days (Fig. 4A,B and Table S1), after which locomotor activity was quantified using the DAM. Flies were also fed vehicle or drugs during the recording period.

**Fig. 4.**
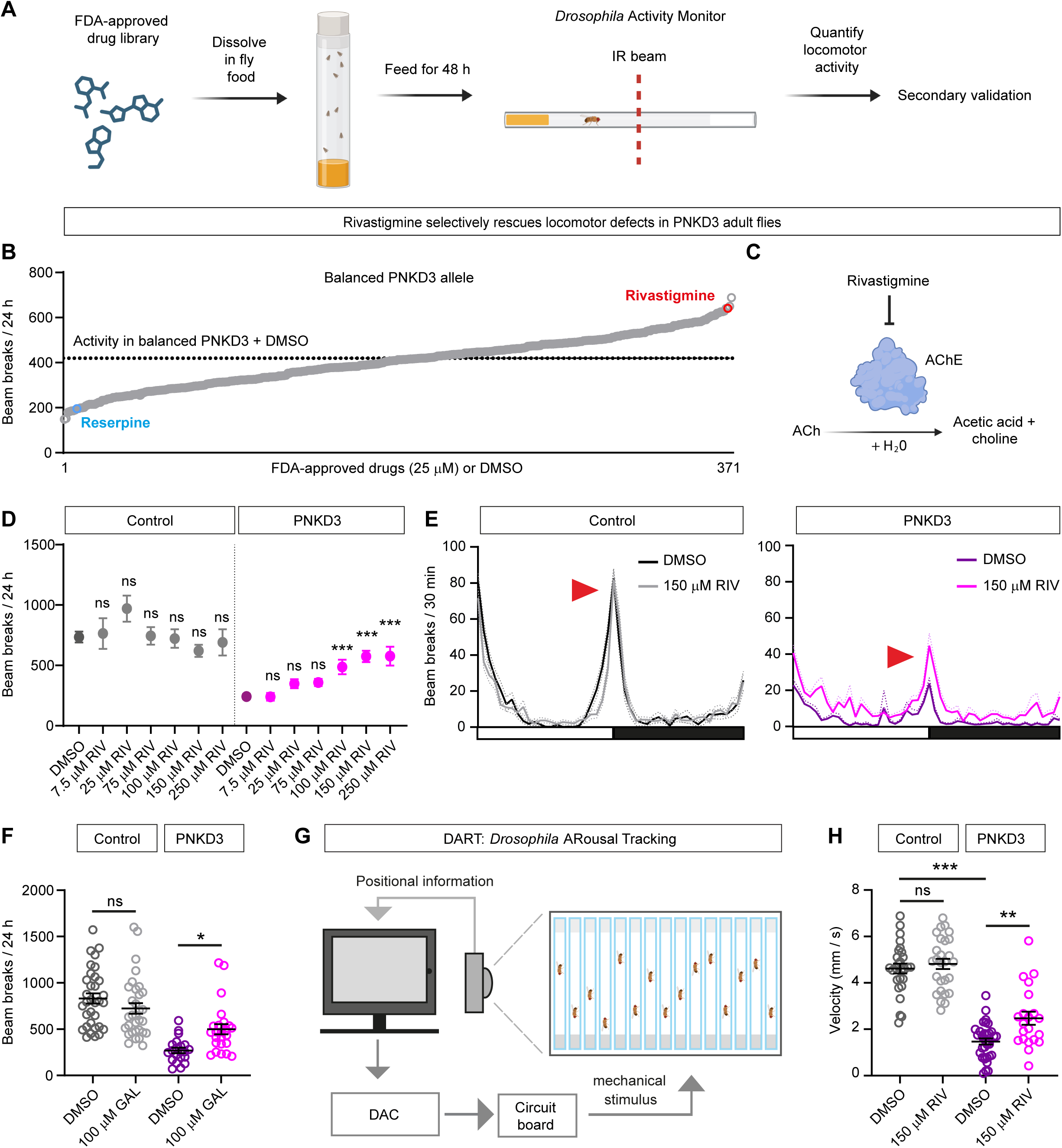
Acetylcholinesterase inhibition partially rescues motor defects in PNKD3 adult flies. **A.** Schematic illustrating the screening protocol to identify pharmacological suppressors of movement defects in PNKD3 adult flies. **B.** Locomotor activity in adult female balanced PNKD3 flies (*slo*^E366G^ allele in trans with the TM6B balancer chromosome) fed 370 FDA-approved drugs (at 25 µM). Overall locomotion (beam breaks in 24 h), quantified by the *Drosophila* Activity Monitor, is rank ordered. Effect of rivastigmine: red. Effect of reserpine: blue. Mean activity in balanced PNKD3 flies fed control vehicle (DMSO): dashed line. N ≥ 5 adult female flies per drug (see Table S1). **C.** Schematic illustrating mode of action of rivastigmine. **D.** Rivastigmine (RIV) enhances overall locomotion in non-balanced PNKD3 adult male flies (N = 10-60) in a dose-dependent manner, but not in controls (N = 8-69). **E.** Mean locomotor activity (beam breaks / 30 mins) across 12 h light: 12 h dark periods in control and PNKD3 adult males fed vehicle (DMSO) or 150 µM rivastigmine. Control + DMSO: N = 69, control + 150 µM rivastigmine: N = 35, PNKD3 + DMSO: N = 60, PNKD3 + 150 µM rivastigmine: N = 36. Arrow: period of peak activity at lights off (ZT12). **F.** Overall locomotion in control and PNKD3 adult male flies fed vehicle (water) or 100 µM galantamine. Left to right, N = 33, 32, 21, and 24. **G**. Schematic of the *Drosophila* ARousal Tracking (DART) – a video-based tracking system. **H.** Peak locomotor velocity in control and PNKD3 adult male flies fed DMSO or 150 µM rivastigmine, following DART-delivered mechanical stimuli. Left to right, N = 27, 27, 34, and 21. Mean values are shown. Error bars: standard error of the mean (SEM). *p<0.05, **p<0.005, *** p<0.0005, ns – p>0.05, Kruskal-Wallis test with Dunn’s post-hoc test (D, F) or one-way ANOVA with Tukey’s multiple comparisons test (H).

As noted above, dextroamphetamine has been shown to improve motor phenotypes in some people with PNKD3 (*6, 17*). Amphetamine enhances extracellular dopamine levels through a mechanism involving the dopamine transporter and vesicular monoamine transporters (VMATs) (*31*). Interestingly, our screen revealed that a drug with the opposing effect on dopamine levels – the VMAT inhibitor reserpine – specifically enhanced the severity of motor defects in PNKD3 flies (fig. S7A). These data suggest that similar neuronal pathways can influence motor dysfunction in humans with PNKD3 and corresponding *Drosophila* models.

We proceeded to define compounds capable of rescuing motor defects in the PNKD3 background. Of the 370 drugs tested, 6 increased overall locomotion by > 50% compared to vehicle-treated flies (Fig. 4B and Table S1). By re-testing these in control and non-balanced PNKD3 male flies, we identified rivastigmine as a specific and dose-dependent suppressor of motor defects in PNKD3 *Drosophila* (Fig. 4B-E). Rivastigmine is a reversible non-competitive inhibitor of acetylcholinesterase (AChE), an enzyme that hydrolyses ACh in synaptic clefts (Fig. 4C) (*32*). Acute feeding of rivastigmine (100-250 µM) increased both total locomotion over 24 h, and peak levels of free-moving locomotor activity, in PNKD3 male flies but not controls (Fig. 4D, E and fig. S7B). Similar specific effects were observed in PNKD3 adult female flies (fig. S7C). Galantamine, a distinct compound that inhibits AChE, also enhanced overall locomotor activity in PNKD3 but not control adult male flies (Fig. 4F).

Rivastigmine elevates the activity of PNKD3 flies across a 12 h light: 12 h dark period (Fig. 4E), raising the possibility that this compound might enhance overall activity through indirect effects (for example, via reduced sleep). To examine this more explicitly, we quantified the velocity of startle responses of control and PNKD3 flies to a mechanical stimulus using a video-based tracking system (Fig. 4G) (*33*). Acute feeding of rivastigmine again specifically enhanced stimulus-induced locomotor velocity in PNKD3 adult male flies (Fig. 4H). Thus, acute AChE inhibition partially rescues locomotor defects caused by BK GOF in PNKD3 flies.

### Rivastigmine rescues rhythmic motor circuit activity in PNKD3 *Drosophila* **larvae**

We next tested whether rivastigmine could restore functionality to VNC motor circuits in PNKD3 *Drosophila* larvae (*15*). We acutely fed early 3^rd^ instar larvae vehicle alone (DMSO) or rivastigmine (150 µM), isolated brains of wandering 3^rd^ instar larvae 48 h later, and optically recorded input from rhythmically active motor circuits to motoneuron dendrites. These experiments revealed a striking genotype-specific effect of rivastigmine on rhythmic activity of larval VNC motor circuits. In control larvae, acute rivastigmine feeding was detrimental to VNC motor circuit activity, partially reducing the proportion of isolated brains exhibiting rhythmic input to motoneurons (Fig. 5A-B, E), the frequency and amplitude of fictive forward waves (fig. S8A, B), and the number of fictive turns (Fig. 5F). In contrast, in PNKD3 larvae, rivastigmine feeding increased the proportion of isolated brains exhibiting rhythmic activity (Fig. 5G-K) and the number of fictive turns (Fig. 5L), without altering the frequency or amplitude of fictive forward waves (fig. S8A, B).

**Fig. 5.**
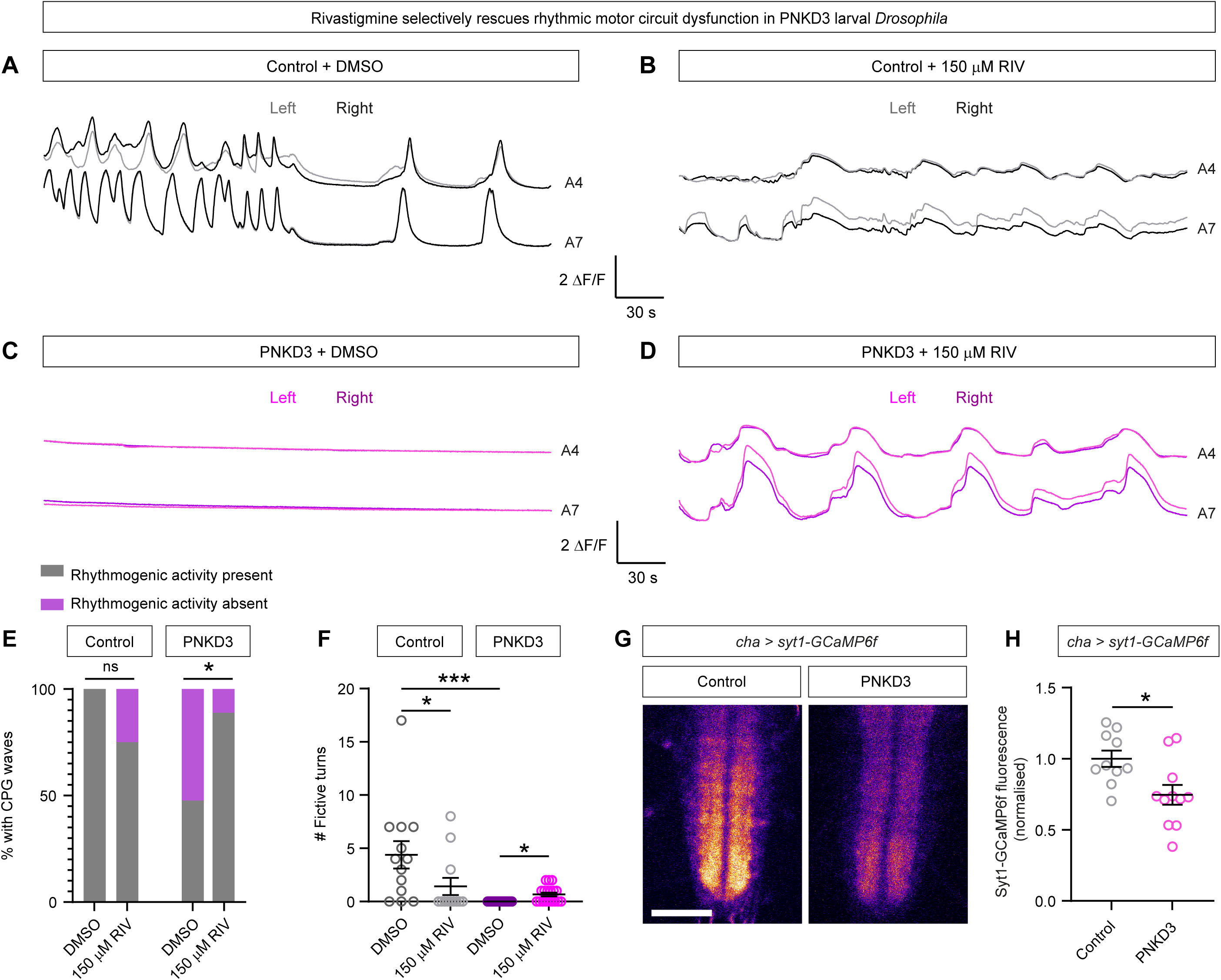
Acetylcholinesterase inhibition partially restores rhythmogenic motor circuit activity in PNKD3 larvae. **A-D.** Representative traces showing fictive peristaltic waves between segments A4 and A7 in control or PNKD3 3^rd^ instar larvae fed 150 uM rivastigmine (RIV) or vehicle control (DMSO). **E.** Contingency table showing % of ex vivo larval brains exhibiting or not exhibiting intrinsic rhythmic input to motoneuron dendrites, from control or PNKD3 larvae fed DMSO or 150 µM rivastigmine. Left to right, N = 13, 12, 21, and 18. **F.** Number of fictive turns in control or PNKD3 larvae fed DMSO or 150 µM rivastigmine. Left to right, N = 13, 12, 21, and 18. **G.** Representative fluorescent images of cholinergic neurons expressing pre-synaptically tagged GCaMP6s in control and PNKD3 VNC of 3rd instar larvae. Scale bar: 100 µm. **H.** Normalised syt1-GCaMP6f fluorescence in control (N = 10) and PNKD3 (N = 11) VNC regions. Mean values are shown. Error bars: standard error of the mean (SEM). *p< 0.05, *** p< 0.0005, ns – p> 0.05, Fisher’s exact test (g) or Kruskal-Wallis test with Dunn’s post-hoc test (h).

The beneficial effect of rivastigmine in PNKD3 larvae suggested that impaired ACh release from VNC neurons may contribute to defective rhythmic activity in larval motor circuits. Indeed, we recently showed that spontaneous neurotransmitter release from cholinergic neurons was reduced across much of the neuropil in pupal brains of PNKD3 *Drosophila* (*16*). To test for a similar effect in the larval VNC, we expressed a synaptically-tagged Ca^2+^-sensor (syt1-GCaMP6f) in larval cholinergic neurons and quantified basal fluorescence in control and PNKD3 backgrounds. There was significantly reduced pre-synaptic Ca^2+^ levels across the VNC in PNKD3 larvae compared to controls (Fig. 5G, H). Since neurotransmitter release in *Drosophila* synapses is highly Ca^2+^-dependent (*34*), these suggest that BK GOF – through developmental and/or acute effects on neurotransmitter release (*9, 16*) – suppresses ACh release from cholinergic neurons in the larval VNC, an effect that may be reversed through rivastigmine ingestion.

### Rivastigmine normalizes burst coordination in PNKD3 mouse spinal motor circuits

We set out to determine whether the results from PNKD3 *Drosophila* translated to PNKD3 mice. We first tested the effects of rivastigmine alone on spinal motor output in the ex vivo preparation. In alignment with previous studies that investigated the effects of AChE inhibitors on spinal motor output (36, 37), rivastigmine applied alone induced very low frequency rhythmic bursting in both littermate controls and PNKD3 mouse pups (fig. S9A-C).

We next examined its effects on fictive locomotion. After an initial bout of fictive locomotion to establish each animal’s baseline level of dysfunction (Fig. 6A, Bout 1, Pre Riv; fig. S10A-C), locomotor drugs were washed out, then reapplied with rivastigmine. Superfusion of rivastigmine with locomotor drugs had little effect in littermate control spinal cords (fig. S11A-B), comprising a subtle enhancement of the precision (fig. S11C) and proportion of left-right alternation (fig. S11D), as well as a slight increase in the frequency of bursting (fig. S11E). In contrast, in emergent PNKD3 mouse pups with disorganised bursting at baseline (Bout 1), there was a clear improvement of locomotor activity following rivastigmine application (Fig. 6B-E: illustrative data from an early neonatal mouse; see fig. S12A-C for illustrative data from a later neonatal PNKD3 mouse pup). Specifically, the onset of fictive locomotor-like activity (0-3 min) was control-like both pre-rivastigmine and plus-rivastigmine. The control-like features of this bursting consisted of high frequency bursting observed in the cross-coherent wavelet plots (Fig. 6D) and corresponding phase plots, which showed typical alternating activity (Fig. 6E). As rhythmic activity continued over time, without rivastigmine, burst duration increased (Fig. 6B), burst frequency decreased (Fig. 6D) and phasing became synchronised (Fig. 6E). With rivastigmine, the previously abnormal burst duration and frequency stabilised, and phasing was transformed to typical alternation (Fig. 6C-E).

**Fig. 6.**
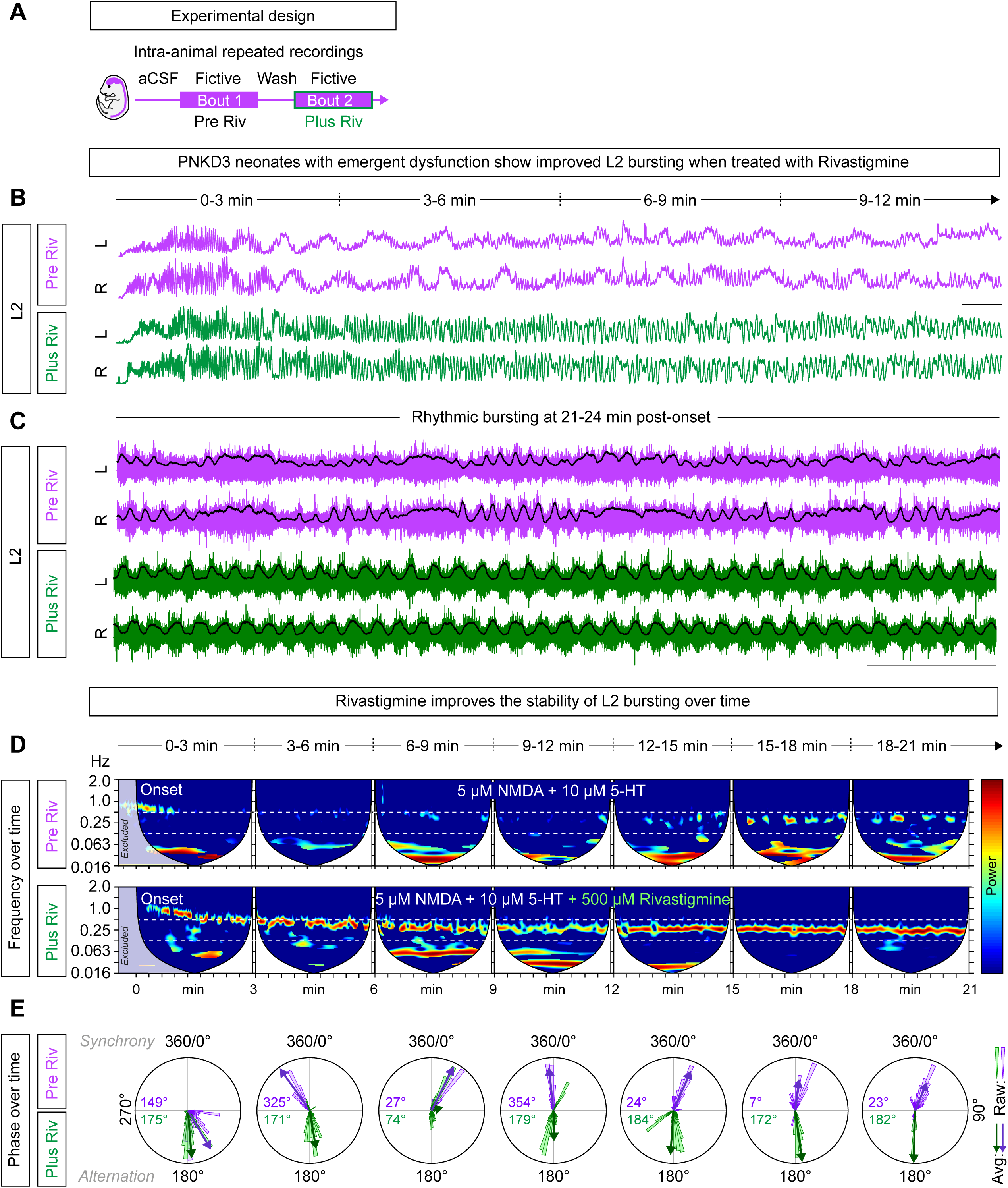
Rivastigmine normalises dysfunctional bursting in emergent PNKD3 neonatal mice. **A**. Schematic illustrating experimental paradigm. Repeated rounds of drug-induced fictive locomotion were performed within subjects to establish baseline dysfunctional bursting (Bout 1, Pre rivastigmine (Riv)), washout, and then rescue-like effects of rivastigmine (Bout 2, Plus Riv). Data shown are from continuous recordings from one animal. **B**. Linear envelopes Pre Riv (magenta) and Plus Riv (green) from left-right L2 from burst onset through 12 mins of bursting. **C**. Expanded view of baseline dysfunctional bursting Pre Riv compared to the rescued bursting in the presence of rivastigmine. Raw ENG traces shown with linear envelopes overlaid (black), sampled from same animal, same root pair, at the same time frame during continuous recordings (21-24 mins post-onset). **D**. Cross-coherent wavelet plots of continuous bursting over time Pre Riv (top row) and Plus Riv (bottom row). Each plot reflects one 3 min window of continuous bursting over time (21 mins shown). **E**. Corresponding phase plots for the same 3 min windows shown above with Pre Riv (green) and Plus Riv (magenta) phase data overlaid onto one circular graph. Arrows and degree values reported inside phase plots reflect the mean phase observed per 3 min bins (magenta text: Pre Riv, green text: Plus Riv). Length of arrow: r-value, a 0.0-1.0 density score that reflects concentration of observations at any particular phase relationship from 0°-360°). Wedges: number of observations at any particular phase relationship with the vector length normalised to the total number of observations per 3 min. Scale bars: 30 s (B, C).

To quantify the rescue effects of rivastigmine we performed structured paired analyses, treating each animal as its own control and comparing its baseline dysfunction (Pre Riv) to its new state (Plus Riv). Pre-rivastigmine, the mean phase relationship at left-right L2 was synchronous-like for all animals (Fig. 7A, fig. S10A-C). Plus-rivastigmine, the mean phase relationship significantly shifted towards typical alternation (Fig. 7B).

**Fig. 7.**
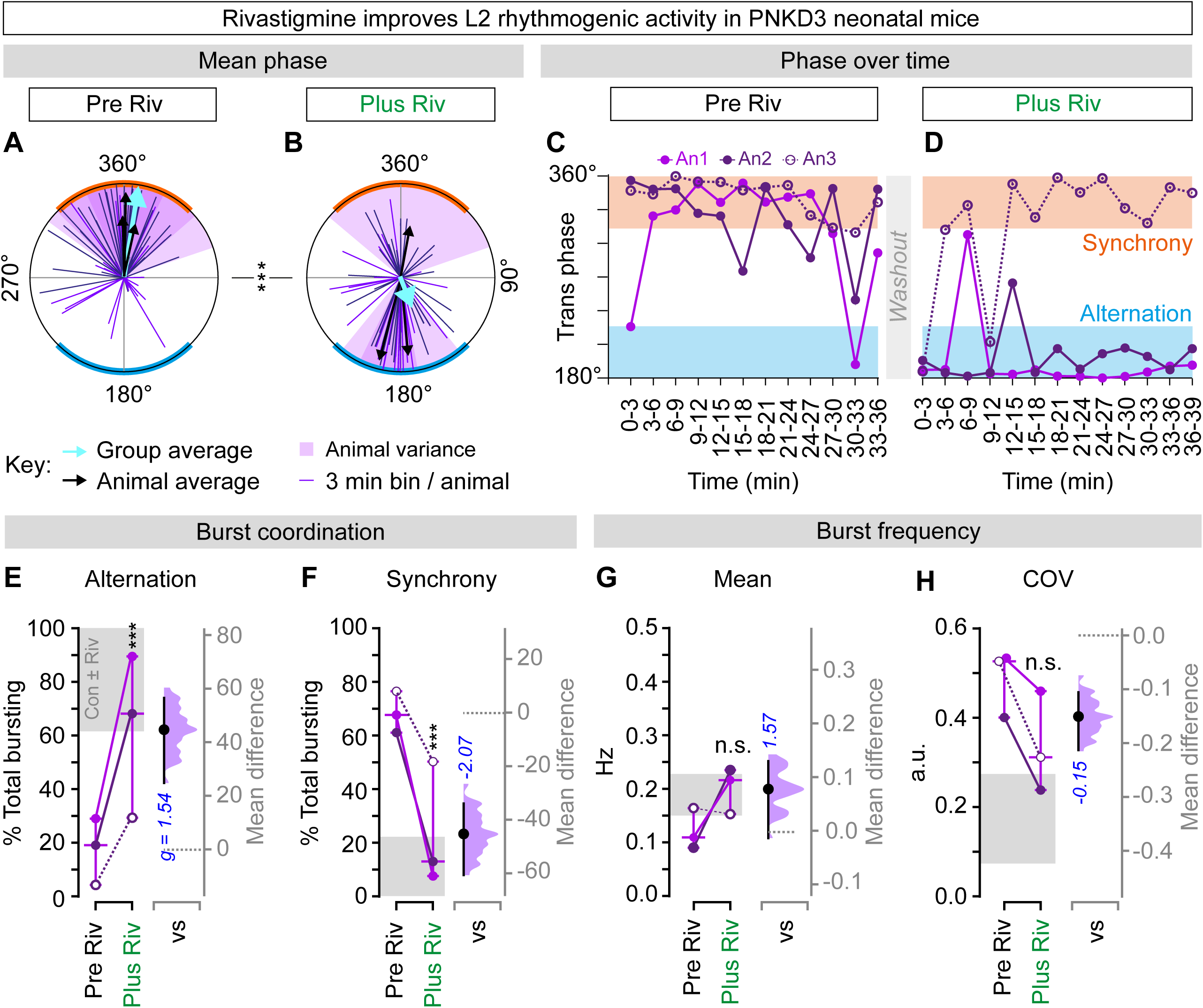
Rivastigmine augments alternation and suppresses synchrony in emergent PNKD3 neonatal spinal cords. Paired data shown from N = 3 mice, each mouse having approximately N = 25 total observations (75 total min) split across Pre rivastigmine (Riv) (N = 12 bins of 3 min, 36 min) and Plus Riv (N = 13 bins, 39 minutes) conditions. **A**. Pre Riv mean phase relationship at bilateral L2 (8.84° ± 5.60°, r-value = 1.00). **B**. Plus Riv mean phase relationship with rivastigmine (159.12° ± 81.98°, r-value = 0.36). ***p<0.001 with U^2^ = 0.733 with paired comparison testing remodelled for within-animal comparisons. Cyan arrow orientation: group mean phase, length: r-value. Purple arrows: individual animal mean phase data, shaded inset: individual animal variances. Lines: mean phase value per 3 min binned window. **C**-**D**. Pre and Plus Riv phase data plotted over time. Phase data were transformed such that values ranging from 0°-180° were mirrored to corresponding values from 180° to 360°. Blue shaded region: range of neurotypical alternation. Orange shaded region: range of abnormal synchrony. Each data point plotted over time reflects the mean phase calculated per 3 min binned windows. Animal 1 (early neonate) plotted in magenta, Animal 2 (late neonate) plotted in dark purple-filled circles, and Animal 3 (late neonate) plotted in dark purple with dashed lines and unfilled circles. Pre and Plus Riv recordings were separated by an aCSF washout period. **E**. Percent total bursting quantified that fell within the alternation profile (135°-180°-225°). Pre Riv (N = 3 mice, 17.49 ± 12.43%) vs Plus Riv (62.38 ± 30.49%), ***p < 0.001 with paired t-test, Hedges’ g = 1.54. Grey shaded region: range observed in littermate controls Pre and Plus Rivastigmine. **F**. Percent total bursting quantified that fell within the synchrony profile (315°-360°/0°-45°). Pre Riv (N = 3 mice, 68.47 ± 7.71%) vs Plus Riv (23.67 ± 23.23%), ***p < 0.001, g = −2.07. **G**. Mean frequency Pre Riv (0.12 ± 0.04 Hz) vs Plus Riv (0.20 ± 0.04 Hz), p = 0.08, g = 1.57. **H**. Frequency coefficient of variation Pre Riv (0.49 ± 0.07 a.u.) vs Plus Riv (0.34 ± 0.11 a.u.), p = 0.24, g = −0.15. Group data are shown as box plots with the minimum, first quartile, median, third quartile, and maximum values with individual mean values overlaid. Mean differences are shown using Gardner-Altman estimation plots illustrating the effect size from a sampling distribution, 95% confidence interval, and mean obtained from bootstrapping (resampling rate of 5,000). Dashed grey line reflects mean difference score of 0.

We then transformed (0°-180° to 180°-360°) and parsed these data into continuous phase over time plots (Fig. 7C, D; each data point reflects average phase calculated from 3 min bins). Barring a few episodic shifts in coordination, synchronous activity was the predominant bursting profile over time for all 3 PNKD3 spinal cords tested pre-rivastigmine (Fig. 7C). Plus-rivastigmine, 2 of the 3 PNKD3 neonatal mice shifted towards alternating activity that was consistent over time (>90% of the total duration). The third PNKD3 neonatal mouse, whose baseline dysfunction was the most severe (∼100% synchronous bursting for 36 min straight), showed a partial rescue effect, consisting of brief periods of typical alternation and decreased precision in the abnormal synchronisation of the flexor-related motor output (fig. S10C).

Finally, to quantify the magnitude of the rescue, within each 3 min binned window (12-13 bins per mouse at Pre Riv and Plus Riv, respectively) we extracted individual regions of interest that met our inclusion criteria for signal analysis (Supplementary Methods), classified bursting in these regions into the aforementioned coordination profiles (Fig. 3), and plotted these data as a percentage of total bursting spent in typical alternation or atypical synchrony. Overall, rivastigmine significantly increased the magnitude of typical alternation. In fact, 2 of the 3 PNKD3 spinal cords fell within littermate control range, with 70-90% of total bursting in typical alternation (Fig. 7E). Correspondingly, rivastigmine significantly reduced the level of synchronous-like bursting (Fig. 7F). Finally, we saw no change in the mean burst frequency or the coefficient of variation of burst frequency (Fig. 7G, H), suggesting that while fundamental rhythm remained unchanged, it was the expression of an abnormal pattern within this rhythm that was normalised by rivastigmine.

Taken together, these data demonstrate that acute application of rivastigmine to isolated spinal cords during fictive locomotion normalises the disrupted circuit activity observed in PNKD3 mice.

## DISCUSSION

The dual voltage- and Ca^2+^-sensing BK channel is highly conserved across Bilateria and plays fundamental roles in modulating action potential shape and firing rate (*8, 35*), spike-frequency adaptation (*36*), neurotransmitter release (*8, 9*), and homeostatic plasticity (*37*), in neurons. Clinical and functional studies clearly demonstrate an association of mis-sense mutations in this channel – some of which enhance voltage- or Ca^2+^-sensitivity – with involuntary movements (*3–7, 10–12, 38–42*). In the case of the gain-of-function D434G allele, motor phenotypes primarily manifest as bouts of dystonia and chorea (*4*) – the hallmarks of PxD (*1*).

Current paradigms posit that dystonia and chorea arise from perturbed synaptic plasticity and neural excitability in supraspinal regions such as the striatum and cerebellum (*43–47*), leading to disinhibition of motor circuits and thus involuntary movements. Indeed, recent electrophysiological analyses have observed increased spontaneous firing of cerebellar Purkinje cells and elevated intrinsic excitability of cortical and hippocampal neurons in PNKD3 mouse models (*13, 14*). We also recently found that, when confined primarily to the *Drosophila* brain throughout development, induction of GOF BK channel expression was sufficient to disrupt movement in adult flies (*16*), supporting a role for brain BK channels in influencing motor control.

Given the above, our findings that BK GOF also disrupts the activity of spinal circuits in mice is striking. Over the past century, it has become clear that neural circuits in the spinal cord organise the rhythm and pattern of muscle contractions required for movement (*48, 49*). Consistent with this, impairment of spinal inhibitory mechanisms that suppress co-activation of antagonistic muscles has been documented in people with PxD (*19*). Our data now reveal that the patterned activity of circuits controlling both left-right and flexor-extensor muscle contractions is disrupted in PNKD3 mice, with aberrant synchronous activity frequently replacing normal alternation; and furthermore, that this effect occurs independently of acute descending input from brain circuits or sensory feedback. These findings are concordant with our recent work showing that spinal cord-specific knockout of the dystonia-linked gene *TOR1A* causes severe dystonic phenotypes in mice (*20*), supporting a key pathological role for spinal circuit dysfunction in movement disorders characterised by dystonia. Our work also reveals detrimental effects of BK GOF on intrinsic rhythmic motor circuit activity in the VNC at all *Drosophila* larval stages, showing that BK channel activity strongly influences motor circuit function in spinal cord or spinal cord-like regions across diverse species.

How might BK GOF disrupt patterned motor circuit activity? Our recent analysis of PNKD3 *Drosophila* revealed that induction of GOF BK channel expression in neurons solely during the development of the adult *Drosophila* nervous system (the pupal stage) was sufficient to disrupt locomotion and cause chorea-like repetitive limb movements in adult flies (*16*). Furthermore, we identified impairments in synaptic maturation in PNKD3 *Drosophila* pupae (*16*). These findings, alongside our results showing disruption of PNKD3 *Drosophila* and mouse motor circuits at early developmental stages, suggest a neurodevelopmental contribution to rhythmic motor circuit dysfunction in these models; a hypothesis concordant with the early onset of involuntary movements in people with PNKD3 (*3, 4*), the frequent incidence of developmental delay and intellectual disability in this cohort (*3*), and the alterations in cerebellar development observed in an independent mouse model of PNKD3 (*13*).

Interestingly, overall locomotor defects in this independent PNKD3 model were partially rescued by intraperitoneal injection of the BK channel blocker paxilline (*13*), indicating that GOF BK channels may also act in mature neurons to influence movement. Yet, whether this rescue involved a suppression of dystonia- or chorea-like phenotypes (at either the organismal or circuit-level) was not examined. In contrast, our work herein shows that inhibition of a non-BK channel target – AChE – can strongly suppress both dystonia- and chorea-like neurophysiological activity within the spinal cord of PNKD3 mice, pointing towards a key process in this domain that may be disrupted downstream of BK GOF: cholinergic neurotransmission.

Acetylcholine is a potent modulator of rhythmogenic motor network activity across species. In *Drosophila* larvae, the majority of excitatory pre-motor neurons are cholinergic (*50*), including command neurons driving forward peristalsis (e.g AcN, A01j), putative rhythm generators (A18f), and downstream activators of motoneurons (e.g A27h, CLI1) (*51–54*). These circuits likely provide feed-forward excitation primarily through nicotinic acetylcholine receptors (nAChRs) (*55*). Modulatory muscarinic AChRs (mAChRs) also play key roles in activating insect motor networks, and correspondingly, inhibition of these receptors suppresses fictive locomotion in *Drosophila* larvae (*56–58*). While most mammalian spinal excitatory circuits are glutamatergic rather than cholinergic, several types of spinal cholinergic interneurons have been identified, including partition neurons in intermediate laminae and some dorsal horn neurons. These represent molecularly distinct cell lineages, as borne out by recent single-cell sequencing that defined an array of spinal cholinergic interneuron subtypes (*59*). Furthermore, AChE (and butyrylcholinesterase) expression has been widely detected in rodent spinal neurons (*60, 61*), indicating numerous potential targets for rivastigmine.

One well-studied subtype of spinal cholinergic neurons is the V0_C_ population, which has been shown to potentiate motor neuron output (*62, 63*). AChE inhibition has similarly been shown to potentiate the amplitude of motoneuron activation during fictive locomotion, an effect that can be suppressed by inhibiting mAChRs (*61, 64*). In contrast, pharmacological activation of mAChRs induces a slow ‘non-motor’ rhythm in the thoracic and lumbar regions of isolated thoracolumbar spinal cords characterized by synchronous activation of flexor/extensor motor units (*65*), a phenotype also observed in PNKD3 mouse pups. In light of this, it is notable that V0_C_ neurons form synapses with inhibitory neurons responsible for reciprocal inhibition (*66*), the type of inhibition that is responsible for flexor-extensor alternation. It is therefore interesting to speculate that disrupting this system could lead to the synchronous activity seen here.

Whether rivastigmine has therapeutic potential for people with PNKD3 and other PxD subtypes remains to be determined. Rivastigmine is approved for use in adults with dementia. In the paediatric population, it has been used in a single patient to treat anti-muscarinic toxicity, with no adverse effect (*67*), and was well-tolerated in a double-blind placebo-controlled trial of children with Down Syndrome (*68*). However, rivastigmine has also been found to induce dystonic movements in a small proportion of elderly people with dementia (*69*), and it is notable that anticholinergics such as trihexyphenidyl, rather than pro-cholinergics, are amongst the most frequently used drugs to treat dystonia (*45*). The mouse PNKD3 models described here and elsewhere (*13, 14*) provide an important means to evaluate rivastigmine’s therapeutic validity in vivo more rigorously, potentially involving manipulations of AChE activity targeted to the spine.

Finally, our overall drug-discovery approach may hold promise to identify further treatments for involuntary movement disorders characterised by dystonia and chorea. Prior investigations have used in vitro or in vivo (*C. elegans*) models to screen for drugs that ameliorate cellular hallmarks of dystonia-causing *TOR1A* mutations, including protein mis-localisation (*70*), formation of nuclear envelope condensates (*71*), and impaired clearance of protein aggregates (*72*). However, whilst these studies are valuable, the relevance of the above cell-level phenotypes to dystonic symptoms is still unclear. Our *Drosophila*-based screen instead focuses on the key organismal phenotype disrupted in PNKD3 and other PxDs: movement. Recent studies of mouse models of dystonia (*73*) and Huntington’s disease (*74*), as well as the *Drosophila* PNKD3 model studied here (*16*), indicate that certain disease-linked mutations act during defined ‘critical periods’ of neurodevelopment to cause motor abnormalities (*75*). In such disorders, motor symptoms may be refractory to drug or gene therapies that directly target disease-linked proteins or genetic mutations, since the critical periods in which they act may have closed prior to patient assessment and diagnosis. An unbiased, movement-based drug-discovery approach, agnostic to disease mechanism, may therefore have particular utility to this class of movement disorders.

## ACKNOWLEDGEMENTS

We thank Dr. Gabriel Aughey and Dr. Simon Lowe for comments on the manuscript. This study was funded by a Wellcome Early Career Award (308298/Z/23/Z) and Dystonia Medical Research Foundation Fellowship (DMRF-PRF-2024-2) to A.D.W; a Dystonia Medical Research Foundation Fellowship (DMRF-PRF-2022-3) to A.M.P; a Wellcome Investigator Award (212285/Z/18/Z) and funding from Action Medical Research & LifeArc (GN2930), the Gatsby Charitable Foundation (GAT3955), and the Medical Research Council (MRC) (MR/V034758/1 and MR/W005204/1) to D.M.K; a Wellcome Trust Discovery Award 227433/Z/23/Z to R.M.B; and a MRC New Investigator Grant (MR/P012256/1) and MRC Senior Non-Clinical Fellowship (MR/V03118X/1) to J.E.C.J. Schematics shown in Figures 1 and 4, and fig. S3, were created with Biorender.com.

## AUTHOR CONTRIBUTIONS

A.D.W – Conceptualization, Methodology, Investigation, Writing - Original Draft, Writing – Review & Editing, Visualization, Funding acquisition. A.M.P. - Conceptualization, Methodology, Investigation, Writing - Original Draft, Writing – Review & Editing, Visualization, Funding acquisition. H.M – Investigation, Methodology, Investigation, Writing – Review & Editing. Y.J – Investigation. N.D – Investigation. N.S-B – Investigation. A.S – Investigation. I.T – Investigation. H.G – Investigation. D.M.K – Supervision, Funding acquisition. R.M.B - Conceptualization, Writing – Original Draft, Writing – Review & Editing, Supervision, Project administration, Funding acquisition. J.E.C.J – Conceptualization, Visualization, Writing - Original Draft, Writing – Review & Editing, Supervision, Project administration, Funding acquisition.

## MATERIALS AND METHODS

### Ethics

Animal procedures were approved by the University College London Animal Welfare and Ethical Review Body and carried out in accordance with the Animal (Scientific Procedures) Act 1986 (Home Office, UK) under project licenses PP2688499 and PPL PAF2788F5. Experiment metadata is reported following the Animal Research: Reporting of In Vivo Experiments (ARRIVE) guidelines of the National Centre for the Replacement, Refinement, and Reduction of Animals in Research (NC3R).

### Generation of the *Kcnma1* D434G knock-in line

The Kcnma1-D434G-EM3-B6 (*Kcnma1*^D434G/+^, PNKD3) mice were prepared by CRIPSR/Cas9 homologous recombination in the C57Bl/6J background. Heterozygous founders were generated by the MRC Harwell’s Genome Editing Mice for Medicine (GEMM) programme (Harwell, UK). Transgenic *Kcnma1*^D434G/+^ mice were validated by genomic sequencing and positive males were bred with C57Bl/6J females. Genotyping was preformed using primers targeted to the D434G SNP and resulting pups were approximately 50:50 for the mutant allele. Subsequent genotyping was performed using the Transnetyx service (genotyping assay available at vendor).

### *Drosophila* stocks and drug screening

Age-matched adult female PNKD3 *Drosophila* (*slo*^E366G^/TM6B) (previously described in ref. (*15*)) were selected for the drug screen. Heterozygosity for the *slo*^E366G^ allele accurately models the dominant effects of the human *KCNMA1*^D434G^ allele (which is heterozygotic in corresponding patients (*4*)). We note that in *Drosophila*, homozygosity for *slo*^E366G^ is lethal (*15*). Female flies were used for the screen to ensure ample drug consumption as female flies have a higher requirement for food intake. The TM6B balancer stock line was used for drug testing to allow for high-throughput screening. Drugs were obtained from the DiscoveryProbe™ FDA-approved Drug Library (APExBIO, L1021) and mixed into standard fly food to a final concentration of 25 µM with 0.25 % v/v DMSO or H_2_O. Approximately 12 flies were placed on drug containing food alongside the appropriate vehicle control for 48 h at a constant temperature (25°C) under 12 h: 12 h light-dark cycles (12L: 12D). Flies were subsequently placed in behavioral tubes with drug-containing fly food, and total locomotion was quantified over the next 12L: 12D cycle in the *Drosophila* Activity Monitor (DAM, Trikinetics inc., MA, USA). The DAM is a high-throughput automated behavioral assay that quantifies free-moving *Drosophila* locomotion via the number of times the individual animal crosses the midpoint of a behavioral tube (*30*). Drugs that increased locomotion over 24 h were repeated in the same format. Male and female flies without the TM6B balancer (*slo*^loxP/+^ (control)) (*15*) or *slo*^E366G/+^ (PNKD3)) were subsequently tested to confirm drug hits and specificity.

### Adult *Drosophila* drug feeding and locomotor analysis

Rivastigmine (Cambridge Bioscience) was fed at increasing concentrations (7.5 – 150 µM) with a constant 0.25 % v/v DMSO to control (*slo*^loxP/+^) or PNKD3 (*slo*^E366G/+^) *Drosophila*. 150 µM rivastigmine was selected as the optimum dose for subsequent experiments. Galantamine (Merck) was fed at 100 µM for 48 h. Spontaneous total locomotion was quantified for 24 h in the DAM following 48 h acclimatisation under 12L: 12D at 25°C. Mechanical stimulus-driven locomotor activity was recorded using the *Drosophila* ARousal Tracking (DART, BFK Lab, UK) system (*33*), as described previously (*15, 16*). Flies were de-winged (mechanically via forceps) for this assay, since the PNKD3 flies have a partially penetrant downturned wing phenotype that meant they were susceptible to becoming stuck on their back following mechanical stimulus. Flies were only included in the analysis if quiescent (< 1 mm / s speed in the 5 min prior to the mechanical stimulation). Stimulus locomotor activity was quantified as the speed of each fly in the first 1 min bin after the stimulus.

### Larval *Drosophila* drug feeding

Larvae were removed from standard fly food by suspension in 20% sucrose, gently washed in distilled H_2_O, and placed on fly food containing 150 µM rivastigmine or DMSO control. Age-matched 3^rd^ instar larvae were selected for experiments 48 h later.

### Live imaging of larval *Drosophila* motor circuit activity

For live fluorescence recordings of larval motor circuit activity, age-matched 3^rd^ instar larvae of *ok371*-Gal4, UAS-*GCaMP6m* (kind gift from Dr. Stefan Pulver (University of St. Andrews), crossed into control or PNKD3 backgrounds, were dissected to isolate the entire CNS (brain and VNC intact). Larvae were dissected and imaged in a recording saline 49 of (in mM): 135 NaCl, 5 KCl, 4 MgCl2, 2 CaCl2, 5 TES and 36 sucrose, pH 7.15 with NaOH, on poly-lysine coated glass dishes. Recordings were taken immediately on a Zeiss LSM 710 confocal microscope at 200 ms intervals for 2000 frames or an Optical Imager (Photometrics Prime BSI CMOS Camera with CoolLED pE-800, Scientifica) at 100 ms intervals over 5 mins (3000 frames). Fluorescence was quantified at 4 ROIs (each of 187 µm^2^ in area) drawn around the dendritic regions of motoneurons in abdominal segments A7 and A4 on each side of the VNC, with background fluorescence subtracted. Peaks in fluorescence indicated increased intracellular Ca^2+^. Forward waves were defined as concurrent contralateral peaks at motoneuron A7 prior to motoneuron A4, backward waves were defined as concurrent contralateral peaks at motoneuron A4 prior to motoneuron A7. Fictive turns were defined as asymmetric fluorescence at only one side of motoneuron A4 and may represent turning or head sweep behavior. Amplitude was quantified from the left A4 motoneuron during peak fluorescence during forward waves. Fluorescence is plotted as ΔF/F over 5 minutes, where F was defined as the minimum fluorescent value occurring over the 5 min period within the ROI, and ΔF represents the fold-change increase in fluorescence from the baseline F.

### Live imaging of presynaptic Ca^2+^ levels

The following *Drosophila* stocks were used to express a presynaptically-tagged GCaMP6f variant in larval cholinergic neurons (obtained from BDSC): w[*]; cha-Gal4 (BDSC #56500), and w[*]; P(y[+t7.7] w[+mC]=20xUAS-syt1GCaMP6f)attP40/CyO (BDSC #95322). 3^rd^ instar larval brains were dissected and imaged in a physiological solution, HL3.1 (*76*), of composition (mM): NaCl – 70, KCl – 5, CaCl_2_ – 1.5 MgCl_2_ – 4, NaHCO_3_ –10, Trehalose – 5, Sucrose – 115, HEPES – 5. Recordings were performed immediately after dissection on a Zeiss LSM 710 confocal microscope with an EC ‘Plan-Neofluar’ 20x/0.50 M27 air objective. The objective pinhole was opened to a maximal setting to enable fluorescent acquisition from the majority of the ventral nerve cord (VNC) region in the z-plane. In larval control and PNKD3 backgrounds, fluorescence activity was measured within a region of interest (ROI) encompassing the VNC. Background fluorescence was subtracted using an additional ROI drawn in the top left corner of the image lacking any neural tissue to yield a corrected value of background-corrected fluorescence within the VNC.

### Neonatal mouse in vitro electrophysiology: spontaneous activity, drug-induced fictive locomotion with and without rivastigmine, and monosynaptic reflex

Detailed methods for the neonatal mouse experiments are provided in the Supplementary Materials and Methods.

