## SUPPLEMENTAL TEXT for "Acetylcholinesterase inhibition restores rhythmic motor circuit activity in animal models of *KCNMA1*-linked dyskinesia"

To whom correspondence should be addressed: r.brownstone@ucl.ac.uk, j.jepson@ucl.ac.uk


This PDF file includes:

**Supplementary Materials and Methods**

**Figs. S1 to S12**

**Table S1**

**Supplementary References 1-7**

### SUPPLEMENTARY MATERIALS AND METHODS

#### Larval crawling and turning behaviour

Age-matched control or PNKD3 $1^{st}$ instar and $2^{nd}$ instar larvae were placed on a 2% agar coated plate with 1 $mm^2$ grid. Larval crawling was recorded through a stereoscope for 3 mins, following a 10 s acclimatisation period. Distance travelled was quantified by number of 1 $mm^2$ squares crossed. Age-matched $3^{rd}$ instar larvae were also placed on 2% agar, and crawling was quantified over a 1 min recording period, following a 10 s acclimatisation period. Turns were defined as a head sweep followed by forward crawling in a different direction.

#### Adult mouse motor performance assays

10-week-old $Kcnma1^{D434G/+}$ mice, balanced for gender, were assayed for motor function with wildtype littermates as control. All animals were single-sex cohoused and were habituated to handling and the experimental environment prior to testing. The experimenter was blinded to genotype during behavioral testing. Mice were challenged to motor assays sequentially with a minimum 1 week break between tasks. All behavioral testing was performed during the animal’s dark cycle.

*Open field locomotion* – Mice were placed in a clean white square arena (50 $cm^2$) and spontaneous locomotion captured via an overhead camera. The arena and experimental room were illuminated by low indirect lighting. The animal then was allowed to explore the arena uninterrupted for 45 mins. Mice were then returned to their home cage and the arena cleaned. Trajectories were captured using automated animal detection (Ethovision, Noldus). The cumulative distance travelled in 5-min intervals was calculated.

*Rotarod* – Mice were challenged on a 3 cm diameter circular profile rotating beam (Ugo Basile) using an accelerating experimental profile: initial 5 rotations per min, increasing to final 40 rotations per min continuously over a 5-min period. Assays started once the mouse was able to balance for at least 10 s at lowest speed. Trials were repeated with a minimum 60 s pause between trials; 4 trails per day over a 3-day period. The time to failure was recorded, or to second pinwheel event (clasping of rod and complete rotation). Trials were stopped after reaching maximum rotation velocity and a maximum 300 s score applied.

*Balance beam* – Mice were placed on an inclined beam (15° angle) and encouraged to traverse to an enclosed target chamber. The beam had a constantly narrowing profile, reducing from 12 mm to 5 mm width over 1 m. After brief pause (10 s), the challenge was repeated 5 times. Trajectories were recorded via two lateral high-definition cameras orientated to capture limb movements. Videos were manually quantified, with both the period to cross and cumulative limb faults from trials 3 to 5 recorded.

#### Neonatal mouse in vitro electrophysiology: fictive locomotion

*Recordings*. All recordings were performed by experimenters blinded to genotypes following previously described methods with the following modifications (*1*). In total, N = 21 neonatal mice aged P1-P5 were used in this study for ex vivo spinal cord recordings.

Human PNKD3 is defined by episodes of involuntary movements that can manifest as dystonia, chorea, ataxia, or other hyperkinetic conditions (*2, 3*). Based on the clinical presentation, we anticipated that PNKD3 mice may show episodic changes to burst coordination over time, and these changes to burst coordination may vary considerably (e.g. normal alternation vs abnormal synchronisation vs phasic dispersion, or an intermediary profile). To identify, describe, and quantify putative in vitro correlates of in vivo paroxysmal dyskinesia in the ex vivo spinal cord, we performed prolonged continuous recordings that ranged from 36 mins to 60 mins in duration, per mouse, using the following experimental pipeline:

1 - aCSF (10 mins): to establish extent of spontaneous activity “at rest”.

2 - fictive locomotion (35-60 mins): to define “baseline” dysfunction.

3 - aCSF (10 mins): washout return to baseline/quiescence.

To screen for intra-animal variability in burst (dis)organisation, a subset of neonatal mice underwent multiple rounds (or bouts) of normal drug-induced fictive locomotion, each bout separated by 10 mins of normal aCSF (wash out) (bout 1 vs bout 2 data from one mouse shown in Fig. 3 and fig. S6). Otherwise, the rest of the cohort continued on with the following:

4 - fictive locomotion plus rivastigmine (35-60 mins): rivastigmine was co-applied with the fictive locomotion cocktail to determine whether and to what extent rivastigmine can rescue burst disorganization in PNKD3 neonates (and whether normal rhythmogenic bursting is altered in littermate controls). Data shown are from 500 µM rivastigmine.

Before settling on the above experimental paradigm, we used N = 11 mice to perform a small pilot study to screen for optimal rivastigmine efficacy across various treatment paradigms (e.g. pre-treat cords with rivastigmine prior to fictive locomotion, start fictive locomotion then perfuse in rivastigmine, co-treat spinal cords with the fictive locomotion cocktail and rivastigmine) and different concentrations (100 µM, 200 µM, and 500 µM).

In our experimental pipeline, rivastigmine was always applied to spinal cords after “baseline” recordings were performed to establish the level of burst dysfunction that could be rescued. That is, we never started our experiments with rivastigmine. To determine whether our technique of repeated, prolonged recording sessions impacted burst fidelity writ large (reflecting a prep viability issue, a potential confound for any later step - including rivastigmine intervention), two cohorts of neonatal mice were used in two separate protocols, each designed to screen for prep viability issues in the context of prolonged ENG recordings:

Prep viability protocol 1 (one cohort of mice): aCSF (10 mins), normal drug-induced fictive locomotion (bout 1, ~ 35-60 mins), washout in aCSF (10 mins), co-application of fictive locomotion cocktail and rivastigmine (bout 2, approximately 35-60 mins), washout in aCSF (10 mins), normal drug-induced fictive locomotion (bout 3, approximately 35-60 mins).

Prep viability protocol 2 (separate cohort of mice): aCSF (10 mins), normal drug-induced fictive locomotion (bout 1, ~ 35-60 mins), washout in aCSF (10 mins), normal drug-induced fictive locomotion (bout 2, ~ 35-60 mins), washout in aCSF (10 mins), normal drug-induced fictive locomotion (bout 3, ~ 35-60 mins).

After completing these prep viability protocols, we then performed intra-animal comparisons to screen for changes in the quality - or fidelity - of rhythmogenic bursting (readouts included signal:noise in burst amplitude, rhythm, burst coordination) at bout 1 vs bout 3, the latter reflecting a stage wherein spinal cords have been subjected to multiple rounds of pharmacological agents lasting 1-2 h total (and thus cords were subjected to 1-2 h of bursting). We saw no signs of degradation in spinal motor output after multiple rounds of testing. Thus, prep viability was not a concern for the prolonged recording sessions required to quantify and describe putative paroxysmal dyskinesia in PNKD3 neonates and the rescue-like effects of rivastigmine.

*Signal visualisation*. Representative traces are shown using raw ENG waveforms and linear envelope overlaid where relevant. To calculate the linear envelope, signals were full-wave rectified and smoothed with a time constant of 0.35 s for the 3 min traces and 10 seconds for the rivastigmine incubation traces.

*Analysis*. Signal analyses were performed by experimenters blinded to genotypes following our previously described methodology (*1*) with several modifications that are incorporated below.

1 - Data segmentation. To begin, using Spike2 software (CED), the raw ENG signal from the prolonged recording sessions (36-60 mins) were down-sampled from 10 kHz to 5 kHz and then segmented into rolling 3 min bins (or epochs), starting at burst onset until washout. Each segmented file - reflecting 3 mins of ENG activity isolated from the

total 36-60 mins of continuous bursting - was then imported into MATLAB-based SpinalCoreN software for subsequent wavelet transformations and signal analysis (*4*).

<u>2 - Wavelet transformations</u>. As previously described (*1*), we removed signal artefacts, filtered and rectified the raw waveforms, then applied a set of continuous wavelet transformations to extract power, frequency, and phase over time from the following root pairs: left-right L2, ipsilateral L2-L5 (left side), ipsilateral L2-L5 (right side), bilateral L5.

<u>3 - Thresholding to isolate regions of interest</u>. In the resultant wavelet transforms, we set the minimum power scale to 64-128 to visualise and localise the biological activity (fictive locomotion) relative to background noise. In doing so, the biological activity was consistently localised within the 0.016 Hz to 4 Hz range. For analysis, within the aforementioned frequency range, we then set a minimum power threshold cut-off of 256-512 to generate regions of interest (ROI) within the power-frequency spectrum to capture the high amplitude bursting over time.

<u>4 - A priori criteria</u>. After ROIs were detected, we then screened them to determine whether they met the following *a priori* exclusion criteria: ROIs that were short duration (<2 seconds, reflecting ~1% of total bursting observed per 3 min binned window), and/or ROIs spatially confined to the cone of influence (and thus subject to edge effects of the wavelet transformation). Any ROI that met one or both of these *a priori* criteria were excluded from signal analysis.

<u>5 - Extracting time-based phase, frequency, power</u>. With the remaining ROIs that met our inclusion criteria, we then extracted prominent neural oscillator related outcome measures (e.g. power, frequency, phase, coherence, r-value) for the aforementioned root pairs (note: data generated at the ROI level were treated as the raw-most signal). For each parameter extracted, there was a corresponding number of observations (reflects the number datapoints based on down sampling frequency) and duration of observations. Here, we used the duration of observations to normalise the data and calculate the relative amount of burst (dis)coordination over time, and reported this outcome as % total bursting (described in detail in the “Duration (or percent total)” section below). After extracting the data from each individual ROI, we then calculated the average for all ROIs embedded within each 3 min binned window, and used these values to calculate the per root per animal average (described in the below paragraph below).

<u>6 - Per root pair per animal, average phase relationship and average burst frequency</u>. To calculate the overall burst coordination relationships observed between the aforementioned root pairs, we first calculated the average phase relationship within each 3 min epoch, respectively. That is, over the continuous recording session, we generated $N = 12$-$13$ continuous datapoints wherein each datapoint reflected the average phase value calculated from 3 mins’ worth of bursting. Then, to calculate the overall phase relationship, we pooled the $N = 12$-$13$ datapoints and calculated the overall average phase value per root pair, per animal. The outcomes from these analyses were then plotted on circular graphs as is routine. The same approach was also used to calculate the writ large average burst frequencies observed at each root pair, respectively, which were plotted as box-whisker plots.

#### 7 - Duration (or percent total) of bursting spent in alternation, synchrony, or phase shift.

To quantify the extent (% total) and nature of changes to burst coordination over time, we first defined the nature of burst coordination by classifying it into 1 of 3 profiles:

Profile 1 - alternation (135°-180°-225°)

Profile 2 - synchrony (315°-360°/0°-45°)

Profile 3 - phase shift (lead: 45°-90°-135°, lag: 225°-270°-315°; note that these data are plotted individually in fig. S5).

Then, to determine the extent (or % total) of bursting observed over the continuous recording sessions that fell within one of the above burst profiles, we performed the following normalisation steps on the raw-most dataset (individual ROIs):

Step 1 - determine the ROI-$\Delta t_{\text{on-off}}$ time stamps for the beginning and end of each ROI that is detected over the 3 min window (“epoch”)

Step 2 - calculate the ROI-$\Delta t_{\text{tot}}$ total duration for each ROI individually

Step 3 - calculate the Epoch-$\Delta t_{\text{tot}}$ total duration of all ROIs detected over the 3 min window

Step 4 - finally, calculate the % total for each ROI relative to the epoch total

After calculating the % total for each ROI relative to the epoch total, we then compared the raw phase value measured for each ROI to the above burst coordination profiles and sorted each ROI (and corresponding outcome measures, e.g frequency, duration, power, all represented in raw form and normalised to % total duration) into the corresponding burst profile. Thus, for (each animal) x (each root pair) x (each burst profile), there is a list of raw and normalised ROIs - all of which are extracted and calculated for each 3 min window (epoch). We used this approach to extract and normalise all ROIs across all epochs (n=12-13 epochs per animal), and then averaged these values together to calculate the overall % total of bursting (represented on raw-most individual ROI level) spent in alternation vs synchrony. These data were then plotted on box-whisker plots.

<u>8 - Signal transformation for plotting phase data over time</u>. To visualise changes in burst coordination over time, a subset of the data were transformed. Specifically, we converted any phase values that fell within 0°-180° to the corresponding 180°-360° range and plotted these newly transformed data on a linear y-axis scale that spanned alternation (180°) to synchrony (360°). These data were then plotted continuously over time (x-axis).

*Silent vs emergent PNKD3*. The above data analysis was performed using coded group designations for blinded and unbiased processing. When we plotted the bilateral L2 % total bursting spent in alternation dataset, we noticed that there was a clear split within one group. One subset of spinal cords showed extensive alternation (>80% total bursting observed, a feature of neurotypical spinal cords) and a separate subset of spinal cords within the same group showed a reduction in left-right alternation (<40%). When we decoded the groups, this was the PNKD3 genotype. That is, there is a subset of PNKD3 neonatal mice that show control-like bursting at the bilateral L2 root pair. This cohort was designated as “silent” as we did not detect ENG signatures consistent with fictive paroxysmal dyskinesia. The other cohort of PNKD3 neonatal mice that showed a clear non-control like burst profile at L2 (decreased alternation, increased synchrony) was designated as “emergent” as these spinal cords bore the electrophysiological signatures of fictive paroxysmal dyskinesia.

For each “silent” PNKD3 mouse that showed normal L2 bursting, we examined bursting at the other root pairs (ipsilateral L2-L5, bilateral L5). Rivastigmine was tested in littermate controls, silent PNKD3, and emergent PNKD3. While these data are not show, the effects of rivastigmine on silent PNKD3 neonatal spinal cord function was similar to that observed in littermate controls.

#### Neonatal mouse in vitro electrophysiology: rivastigmine incubation

To reveal what effect rivastigmine has on intrinsic spinal motor output in the absence of excitatory amino acids (fictive locomotion cocktail), a subset of littermate control and PNKD3 neonatal mice were incubated with rivastigmine alone. Briefly, N=3 littermate controls and N=6 PNKD3 neonates aged P2-P5 had their spinal cords harvested, underwent recordings in normal aCSF to measure spontaneous activity, 45-60 mins of drug-induced fictive locomotion, approximately 10-15 mins of washout with aCSF, followed by 60 mins of rivastigmine treatment (500 µM) of which the last 30 mins were recorded for subsequent burst visualization (fig. S9).

#### Neonatal mouse in vitro electrophysiology: monosynaptic reflex

*Preparation*. Experiments were performed as previously described (*1*). Briefly, N = 5 littermate controls ($Kcnma1^{+/+}$) and N = 7 PNKD3 mice ($Kcnma1^{\mathrm{D434G}/+}$) mice aged P7-P11 were anaesthetized with an i.p. injection of ketamine:xylazine, decapitated, and eviscerated as described above. Spinal cords - from thoracic to sacral segments -

were rapidly dissected with dorsal and ventral roots attached, longitudinally hemisected through the anterior median fissure, and transferred to a chamber filled aCSF that was with warmed (28-30°C) and continuously bubbled.

*Recordings*. Electrophysiological recordings were performed as previously described with the following modifications: recordings were confined to L4 and L5, and the stimulus intensity range was expanded beyond 10.5x motor threshold as needed until the maximally evoked response amplitude was obtained.

*Reflex visualization*. N = 2 P9 littermates (control and PNKD3) are plotted as representative examples of the stimulus-dependent increase in evoked response amplitude (data shown are L5 MSR). N = 10 sweeps per stimulus intensity per mouse are shown (gray) with the average waveforms overlaid with genotype colour-coded lines.

*Analysis*. Reflex data were analysed across all motor thresholds using a modified approach to our previously described protocol, using the same custom-written code for Signal (code is available at https://github.com/Brownstone-lab as well as our open access UCL Research Data Repository). The following outcome measures - all designed to detect a potential enhancement of motor pool excitability - were added to our analysis pipeline:

%MSRmax. In this study we used %MSRmax as a method to normalise the data to better screen for changes in the excitability of the motor pool. Our rationale was predicated on the notion that identifying the maximum amplitude of the evoked response is unambiguous while identifying motor threshold can be challenging experimentally (e.g. in older spinal cords, there is an increasingly narrow window in setting the minimum voltage required to identify and record at threshold vs supra-threshold). Briefly, for each animal each root pair, we identified the maximal evoked response amplitude (MSRmax). Then, using this value as a reference point (100%), we scaled the lower stimulus intensities to this maximal value such that lower stimulus intensities are reported as a % of MSRmax.

*In vitro* recruitment curve. To screen for shifts in the *in vitro* recruitment curve that would suggest changes in the excitability of the lumbar motor pool, we first normalised the evoked response amplitudes to MSRmax on a root-by-root, animal-by-animal basis (data now reported as a %MSRmax). Normalisation was performed for each trial at each stimulus intensity (n=4-10 trials per xMT). We then calculated the average normalised evoked response amplitude across all trials, per stimulus intensity respectively. This generated a recruitment curve wherein the monosynaptic reflexes are plotted as a function of increasing stimulus intensity (xMT) relative to the normalised evoked response amplitude (%MSRmax). Recruitment curves were calculated for each animal, each root pair, across an *a priori* set of multiples of motor threshold used during recordings. Group averages within each multiple of motor threshold were then calculated and overlaid onto the individual animal data.

Minimum voltage for identifying motor threshold. We recorded and plotted the absolute minimum voltage setting used on the stimulator to evoke motor threshold.

<u>%MSRmax for motor threshold</u>. To screen for changes in motor threshold, we normalised the amplitude of the minimally evoked response (1.0 xMT) to MSRmax and then plotted and quantified these data.

<u>Absolute amplitude of maximal evoked response</u>. The average absolute amplitude of the maximally evoked response was calculated from n=4-10 traces per root, per animal and plotted.

#### Statistical analysis.

Statistical analyses were performed using GraphPad Prism (v9), SigmaPlot (v22), MATLAB-based SpinalCoreN (v2018b), and Data Analysis with Boostrap-coupled ESTimation Python script (DABEST) (*5*). Differences between groups were considered statistically significant at $p \leq 0.05$ with two-tailed p-values reported where applicable. Experimental units are defined in the figure legends.

*Normality and equality of variance*. Data were tested for normal distributions using the Shapiro-Wilk test. Equality of variance was tested using Brown-Forysthe analysis of variance, Levene’s test, Welch’s test, or F-test.

*Mean comparisons*. Means were compared using either paired t-tests, independent t-tests with or without Welch’s correction for unequal variance, Mann-Whitney non-parametric test, or one-way ANOVAs followed by Tukey’s post hoc t-test with p-value corrections for multiple comparisons or the Sidak multiple comparisons test.

*Circular statistics*. Burst coordination datasets were analysed using Watson’s non-parametric $U^2$ test as previously described, including test restructuring for within pair comparisons (*6, 7*).

*Data presentation and estimation statistics*. Mouse group data are shown as box plots with the minimum, first quartile, median, third quartile, and maximum values. Individual mean values are shown as filled circles overlaid onto the box plots. Mean differences are shown using Gardner-Altman estimation plots illustrating the effect size from a sampling distribution, 95% confidence interval, and mean obtained from bootstrapping (resampling rate of 5,000x).

### SUPPLMENTARY FIGURE LEGENDS

**Fig. S1. Fictive turns are disrupted in $3^{rd}$ instar *slo*$^{E366G/+}$ (PNKD3) larvae. A.** Illustrative epi-fluorescent images of GCaMP6m expressed in motor neurons (*ok371 > GCaMP6m*) of a control $3^{rd}$ instar larval brain during a fictive forward wave. Yellow arrows show propagation of the fictive wave, characterised by synchronous bilateral excitation travelling from posterior to anterior abdominal segments. **B.** Illustrative epi-fluorescent image of a fictive turn, characterised by asymmetric excitation of the anterior abdominal segments. Scale bars in A-B: 100 μm. **C-E.** Quantification of the number of fictive turns during the recording period in $1^{st}$ (C), $2^{nd}$ (D), and $3^{rd}$ (E) instar control or PNKD3 larvae (N = 8 and 9, N = 5 and 5, N = 6 and 7, respectively). Mean values are shown. Error bars: standard error of the mean (SEM). *$p < 0.05$, ns – $p > 0.05$, Mann Whitney test.

**Fig. S2. Disrupted crawling and turning behaviour in PNKD3 larvae. A-C.** Distance travelled in control or PNKD3 larvae quantified by number of squares crossed (1 $mm^2$) for (A) 1st (N = 14 and 9) and (B) $2^{nd}$ instar larvae (N = 6 and 5), or quantified by distance travelled (mm) for (C) $3^{rd}$ instar larvae (N = 16 and 16). **D-F.** Turning behaviour in control or PNKD3 larvae, quantified by the number of turns in the recording period for (D) $1^{st}$ instar (N = 14 and 9), (E) $2^{nd}$ instar (N = 6 and 5) or (F) 3rd instar (N = 16 and 16 larvae). Mean values are shown. Error bars: standard error of the mean (SEM). *$p < 0.05$, **$p < 0.005$, ***$p < 0.0005$, ns – $p > 0.05$, unpaired t test (A, C-F) or Welch’s t test (B).

**Fig. S3. *Kcnma1*$^{D434G/+}$ (PNKD3) mice exhibit locomotor dysfunction. A.** Schematic of open field test. **B**. Distance travelled in control (N = 19) and PNKD3 (N

= 17) adult mice. **C.** Schematic representation of accelerating rotarod assay. **D**. Time to failure (s) over 12 trials (performed over 3 days) in control (N = 10) and PNKD3 (N = 12) adult mice. **E-G**. Average time to failure (s) in control (N = 10) and PNKD3 (N = 12) adult mice across trials occurring during days 1 (**E**), 2 (**F**), and 3 (**G**). **H**. Schematic of inclined balance beam assay. **I-J**. Mean crossing period (**I**) and cumulative foot-faults (**J**) in control (N = 8) and PNKD3 (N = 7) adult mice crossing the balance beam. *$p < 0.05$, **$p < 0.005$, *** $p < 0.0005$, ns – $p > 0.05$, Welch’s t-test (B, F, L, J) or Mann-Whitney U-test (E, G). Group data shown as box-whisker plots with individual data overlaid. Mean differences are also visualised using Gardner-Altman estimation plots showing the effect size from a sampling distribution, 95% confidence interval, and mean obtained with bootstrapping.

**Fig. S4. Spinal-mediated monosynaptic reflex is unaltered in PNKD3 postnatal mice.** **A-F**. Representative traces of the stimulus dependent increase in the monosynaptic reflex (MSR). Data shown from postnatal day 9 littermates with n=10 sweeps (grey) per multiple of motor threshold tested (1.0xMT, 1.2xMT, 1.5xMT, 2.0xMT, 5.0xMT, 10.0xMT - the maximal evoked response, $MSR_{max}$). Averaged waveform overlaid (black and magenta for littermate control and PNKD3, respectively). Percentages reflect evoked response amplitude when normalized to MSRmax. **G**. In vitro correlate for H-reflex recruitment curve with evoked responses recorded across increasing stimulus intensity (xMT) normalized and plotted relative to $MSR_{max}$. **H**. L4 MSR recruitment curves from N=4 littermate controls and N=6 PNKD3 neonatal mice aged postnatal day 7-11 with calculated group averages overlaid. **I**. As described for L4 MSR, with N=4 littermate controls and N=6 PNKD3 neonatal mice. **J**. Group data plotted as box-whisker plots for the lower stimulus intensities shown in **H** and **I**. **K-L**.

Absolute minimum stimulation voltage for eliciting L4 and L5 motor threshold. L4: littermate control 2.03 ± 0.30 mV vs PNKD3 1.98 ± 0.25 mV. L5: littermate control 1.70 ± 0.22 mV vs PNKD3 2.26 ± 0.51 mV, $p = 0.15$ (genotype) and $p = 0.77$ (segment) with two-way ANOVA. **M-N**. Normalized amplitude of motor threshold for L4 and L5 MSR. L4: littermate control 4.62 ± 1.44% vs PNKD3 4.20 ± 1.92%. L5: littermate control 3.22 ± 1.51% vs PNKD3 4.96 ± 2.41%, $p = 0.54$ (genotype) and $p = 0.99$ (segment). One littermate control animal was excluded from analysis as recording true motor threshold was not feasible due to technical challenges (narrow voltage range yielded either sub-threshold or supra-threshold at >15% $MSR_{max}$, see methods for details). **o**. Absolute minimum voltage of motor threshold plotted relative to normalized amplitude of motor threshold (open circles = L4, filled circles = L5). **P**. Absolute amplitude of the maximal evoked response ($MSR_{max}$) at L4 and L5. Group average data shown as a box-whisker plot with raw data (n=4-10 traces per animal) shown as a scatter dot plot. L4: littermate control 1.66 ± 085 mV vs PNKD3 2.38 ± 0.80 mV. L5: littermate control 3.48 ± 0.90 mV vs PNKD3 3.42 ± 2.41 mV, $p = 0.62$ (genotype) and $p = 0.053$ (segment) with two-way ANOVA. **Q**. Latency to onset of motor threshold at L4 and L5, respectively. L4: littermate control 7.11 ± 1.46 ms vs PNKD3 5.79 ± 0.46 ms. L5: littermate control 5.79 ± 0.25 ms vs PNKD3 6.70 ± 1.51 ms, $p = 0.67$ (genotype) and $p = 0.93$ (segment). **R**. Latency to onset of the maximal evoked response at L4 and L5, respectively. L4: littermate control 4.18 ± 0.51 ms vs PNKD3 4.17 ± 0.45 ms. L5: littermate control 4.32 ± 0.23 ms vs PNKD3 4.37 ± 0.40 ms, $p = 0.93$ (genotype) and $p = 0.34$ (segment).

**Fig. S5. The spectrum of dysfunctional bursting produced at the level of the lumbar spinal cord in emergent PNKD3. A**. Dysfunctional bursting over time at left-right L2 in a P2 PNKD3 emergent neonatal mouse (linear envelope shown, scale bar: 30 s). **B-S**. Coordination plots all PNKD3 neonatal mice with emergent dysfunction. Columns reflect individual animals (animal IDs 1-9) plotted over postnatal maturation. Rows reflect root pairs analyzed. Top row: left-right L2 (purple) and left-right L5 (blue). Bottom row: ipsilateral L2-L5, including left side (relative to field of view, purple) and right side (blue)**.** Perimeter of circular plots are colour-coded to reflect the previously described burst coordination profile (see Fig. 4). Orange denotes synchrony (315°-360°/0°-45°), blue denotes alternation (135°-180°-215°), and yellow/orange denoting phase shifted (yellow = lead from 45°-90°-135°, orange = lag from 225°-270°-315°). Numbers reported at the four corners bordering each individual phase plot reflect each animal’s % total bursting observed spent at the aforementioned burst coordination profile. **T-W**. Graphs of the percentages as described above. **X**. Box-whisker plots of the % total bursting observed spent in alternation or synchrony across all root pairs assessed at the group level (total) as well as split by postnatal age (early neonate at P2-P3 vs late neonate at P4-P5).

**Fig. S6. PNKD3 neonatal mice show a spectrum of burst discoordination profiles.** Per row: 7 circular graphs that reflect burst coordination observed across 42 mins of continuous ENG recordings observed per animal, per root pair (refer to y-axes for genotype, root pair, and burst profile annotations). Within each row, one circular plot reflects the phase data collected from 6 mins of continuous bursting. This 6 min is colour-coded wherein the first half (for example, t: 0-3 min) is shown in magenta and the second half (t: 3-6 min) is shown in blue. **A**. Representative example of alternating activity at left-right L2 in a P4 littermate control (animal ID: an4). **B**. Representative example of alternating activity at ipsilateral L2-L5 in a P1 littermate control (animal ID:

an1). **C-G**. Plots shown are from emergent PNKD3 neonatal mice. **C**. PNKD3 burst profile: continuous disorganization with data collected from ipsilateral L2-L5 in a P3 PNKD3 mouse (animal ID: an3, same mouse flagged in Fig. 3 that had over 70% alternation). Continuous disorganization marked by lack of a stable burst coordination profile over time. **D**. PNKD3 burst profile: continuous disorganization with data collected from left-right L2 at P3 (animal ID: an4). **E**. PNKD3 burst profile: synchronized with data collected from left-right L2 at P3 during a second bout of fictive locomotion (animal ID: an3, same mouse flagged in Fig. 3). Synchronized profile marked by consistent and stable in-phase activity over time. **F**. PNKD3 burst profile: episodic paroxysms with data collected from left-right L2 at P3. Paroxysms marked by brief shifts towards synchrony in otherwise stable alternating burst coordination profile over time. **G**. PNKD3 burst profile: episodic paroxysms with data collected from left-right L5 at P4. Paroxysms marked by brief shits towards alternation in otherwise stable synchronous burst coordination profile over time.

**Fig. S7. Opposing effects of reserpine and rivastigmine on locomotor activity in adult PNKD3 flies. A.** Overall locomotion (beam breaks per 24 h in *Drosophila* Activity Monitor) in control ($slo^{\text{loxP/+}}$) and PNKD3 ($slo^{\text{E366G/+}}$) adult male flies fed vehicle (DMSO) or 25 μM reserpine (RES). Left to right, N = 32, 15, 36, and 20. **B.** Rivastigmine (RIV) enhances peak locomotor activity (occurring in the 1 h period following lights-off in 12 h light: 12 h dark conditions) in non-balanced PNKD3 ($slo^{\text{E366G/+}}$) adult male flies. Left to right: N = 69, 35, 60, 36. **C.** Rivastigmine (RIV) enhances overall locomotion (beam breaks per 24 h) in PNKD3 adult female flies in a dose-dependent manner, but not in controls. control: N = 10-70. PNKD3: N = 9-80.

Mean values are shown. Error bars: standard error of the mean (SEM). $*p < 0.05$, $**p < 0.005$, ns – $p > 0.05$, Kruskal-Wallis test with Dunn’s post-hoc test.

**Fig. S8. Rivastigmine does not rescue changes in the frequency or amplitude of forward fictive peristaltic waves in PNKD3 *Drosophila* larvae. A**. Frequency of forward fictive peristaltic waves in control or PNKD3 larvae fed DMSO or 150 µM rivastigmine. Left to right, N = 13, 12, 21, and 18. **B**. Amplitude of forward fictive peristaltic waves in control or PNKD3 larvae fed DMSO or 150 µM rivastigmine. Left to right, N = 30, 25, 31, and 30. Mean values are shown. Error bars: standard error of the mean (SEM). $**p < 0.005$, $***p < 0.0005$, ns – $p > 0.05$, Kruskal-Wallis test with Dunn’s post-hoc test.

**Fig. S9. Rivastigmine induces low frequency rhythmic activity at L2 in control mouse pups. A**. Linear envelopes of Rivastigmine-induced rhythmic bursting at left-right L2 in littermate control (top 2 waveforms) and PNKD3 neonatal mice (bottom 2 waveforms). Shaded inset at the right reflects washout period when cords were switched from 500 µM Rivastigmine to aCSF. Scale bar: 100 s. **B-C**. Expanded view of dashed box shown in a with raw ENG signal and linear envelope overlaid. Scale bar: 30 s.

**Fig. S10. Rivastigmine does not disrupt normal rhythmogenic output in littermate controls. A**. Experimental paradigm. Intra-animal repeated recordings pre- (Bout 1) and plus-Rivastigmine (Bout 2, 500 µM). The two bouts of drug-induced bursting are interspersed with an aCSF washout. Left-right L2 data are shown from one littermate control pre- (grey) and plus-Rivastigmine (green). **B**. Drug-induced fictive locomotion pre- and plus-Rivastigmine at ~ midpoint of continuous recordings. Raw ENG shown with linear envelope overlaid. Scale bar: 30 s. **C**. Burst coordination at left-right L2 pre-Rivastigmine (mean phase $179.89° \pm 8.20°$ with r-value = 0.99) vs plus-Rivastigmine (mean phase $184.50° \pm 7.46°$ with r-value = 0.99), $U^2 = 0.180$, $p > 0.05$. Data shown are from N = 3 littermate control mice with N = 36 and 37 observations pre and plus-Rivastigmine, respectively. Cyan arrow: mean phase, black arrows: individual animal mean phase, shaded inset: individual animal circular variance (overlaid, saturation of shaded region reflects concentration of observations), black lines: average phase per 3 min binned window per animal. **D**. Quantification of % total bursting analyzed that was spent in alternation pre-Riv (75.00 ± 11.90%) vs plus-Riv (90.07 ± 13.27%), $p = 0.21$ with paired t-test, Hedges’ $g = 0.96$. Quantification of % total bursting analyzed that was spent in synchrony pre-Riv (13.12 ± 5.91%) vs plus-Riv (4.85 ± 7.04%), $p = 0.16$, Hedges’ $g = -0.37$. **E**. Quantification of burst frequency pre-Riv (0.18 ± 0.02 Hz) vs plus-Riv (0.21 ± 0.01 Hz), *$p = 0.034$, $g = 1.32$.

**Fig. S11. Per animal quantification of Rivastigmine-mediated burst normalization at left-right L2. A**. Data shown from An1 (postnatal day 2). Circular phase plots: pre-rivastigmine, the mean phase was $12.80° \pm 58.58°$ with r-value = 0.59. Percent total bursting observed over time was 29% alternation, 3% phase-shifted, and 68% synchrony. Plus-rivastigmine, the mean phase was $174.33° \pm 32.12°$ with r-value = 0.85. Percent total bursting observed overtime was 90% alternation, 3% phase-shifted, and 7% synchrony. Black arrow in phase plot reflects animal mean phase, purple lines reflect mean phase per 3 min binned window, shaded inset (slices of varying saturation levels) reflects the raw observational data for each 3 min binned window. Low saturation reflects fewer observations clustered at any particular phase value from 0°-360° throughout the total bursting quantified, high saturation reflects a concentration of observations at any particular phase value. Line plots: same data are now plotted as a function of phase over time using transformed phase that now varies from 180° to 360°. Each datapoint reflects the mean phase calculated from a 3 min binned window with the purple shaded region representing the variance about calculated mean phase. R-value data over time are plotted on the right y-axis (grey). **B.** Data shown from An2 (postnatal day 5). Circular phase plots: pre-rivastigmine, the mean phase was 358.32° ± 51.52° with r-value = 0.66. Percent total bursting observed over time was 19% alternation, 20% phase-shifted, and 61% synchrony. Plus-rivastigmine, the mean phase was 194.68° ± 24.66° with r-value = 0.91. Percent total bursting observed over time was 68% alternation, 19% phase-shifted, and 13% synchrony. Corresponding phase over time data are plotted below. **C**. Data shown from An3 (postnatal day 5) that showed a partial rescue effect. Circular phase plots: pre-rivastigmine, the mean phase was 0.92° ± 24.66° with r-value = 0.91. Percent total bursting observed over time was 4% alternation, 19% phase-shifted, and 77% synchrony. Plus-rivastigmine, the mean phase was 10.68° ± 61.19° with r-value = 0.57. Percent total bursting observed over time was 30% alternation, 20% phase-shifted, and 50% synchrony. Corresponding phase over time data are plotted below. Note that this animal had almost complete synchronised activity over time and rivastigmine conferred a partial rescue marked by an incomplete shift towards alternation (with increased variance and a lower r-value).

**Fig. S12. Rivastigmine improves bursting in emergent PNKD3 late neonatal mice.** Continuous data shown from one postnatal day 5 PNKD3 neonatal mouse pre- and plus-Rivastigmine (500 μM). **A**. Linear envelopes of 12 min of continuous bursting observed at left-right L2 pre- (magenta) and plus-Rivastigmine (green) beginning at burst onset (shaded inset on left). Scale bar: 30 s. **B**. Raw ENG with linear envelopes overlaid of ~ midpoint of drug-induced fictive locomotion pre- and plus-Rivastigmine. Scale bar: 30 s. **C**. Cross-coherent wavelet transformations of the ENG signals shown in panel A.
