## Supplementary figures and images for "Acetylcholinesterase inhibition restores rhythmic motor circuit activity in animal models of *KCNMA1*-linked dyskinesia"

### FIGURE S1

#### Fig. S1

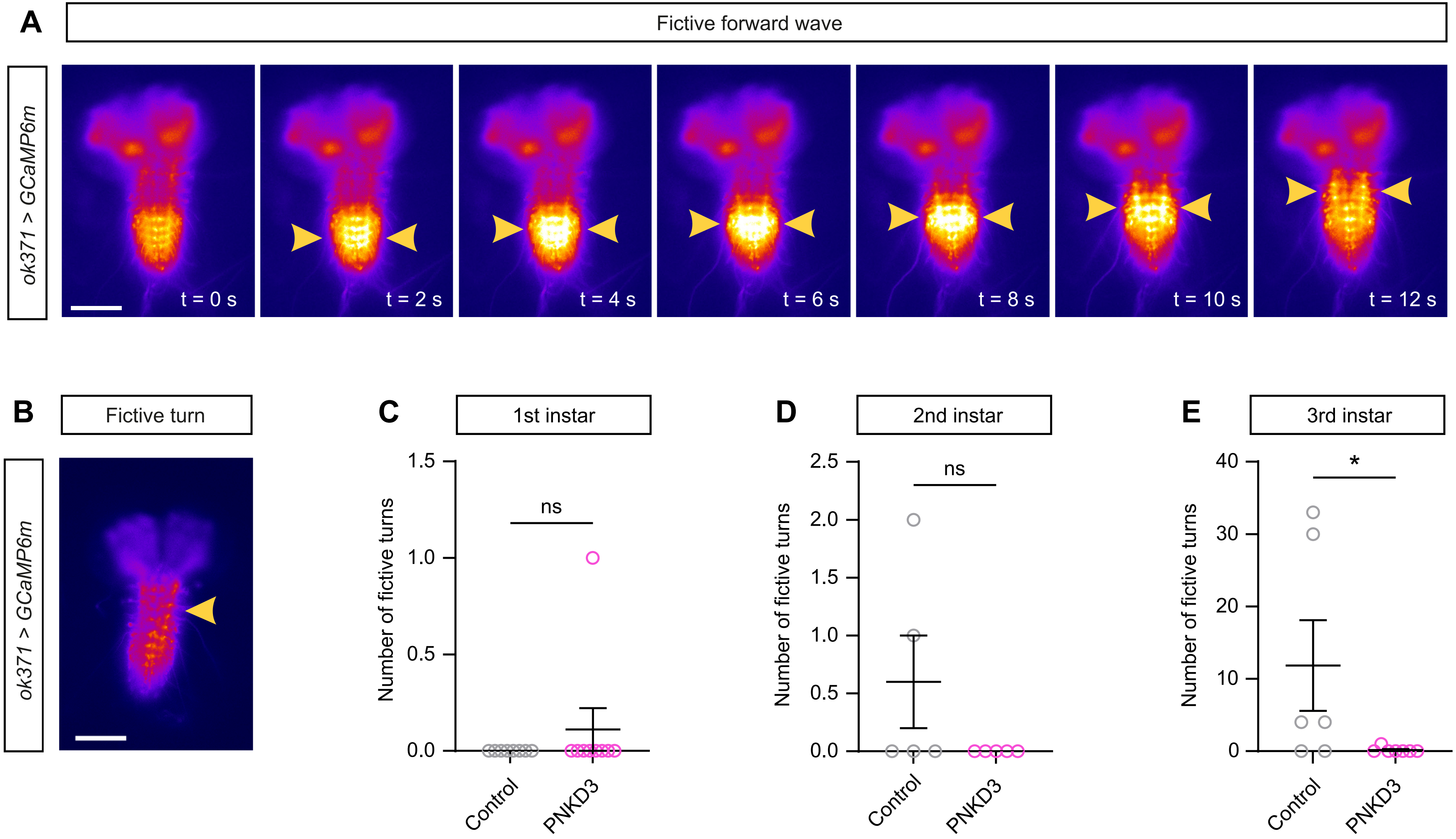


A
Fictive forward wave
ok371 > GCaMP6m
t = 0 s
t = 2 s
t = 4 s
t = 6 s
t = 8 s
t = 10 s
t = 12 s
B
Fictive turn
ok371 > GCaMP6m
C
1st instar
Number of fictive turns
1.5
1.0
0.5
0.0
ns
Control
PNKD3
D
2nd instar
Number of fictive turns
2.5
2.0
1.5
1.0
0.5
0.0
ns
Control
PNKD3
E
3rd instar
Number of fictive turns
40
30
20
10
0
*
Control
PNKD3

### FIGURE S2

#### Fig. S2

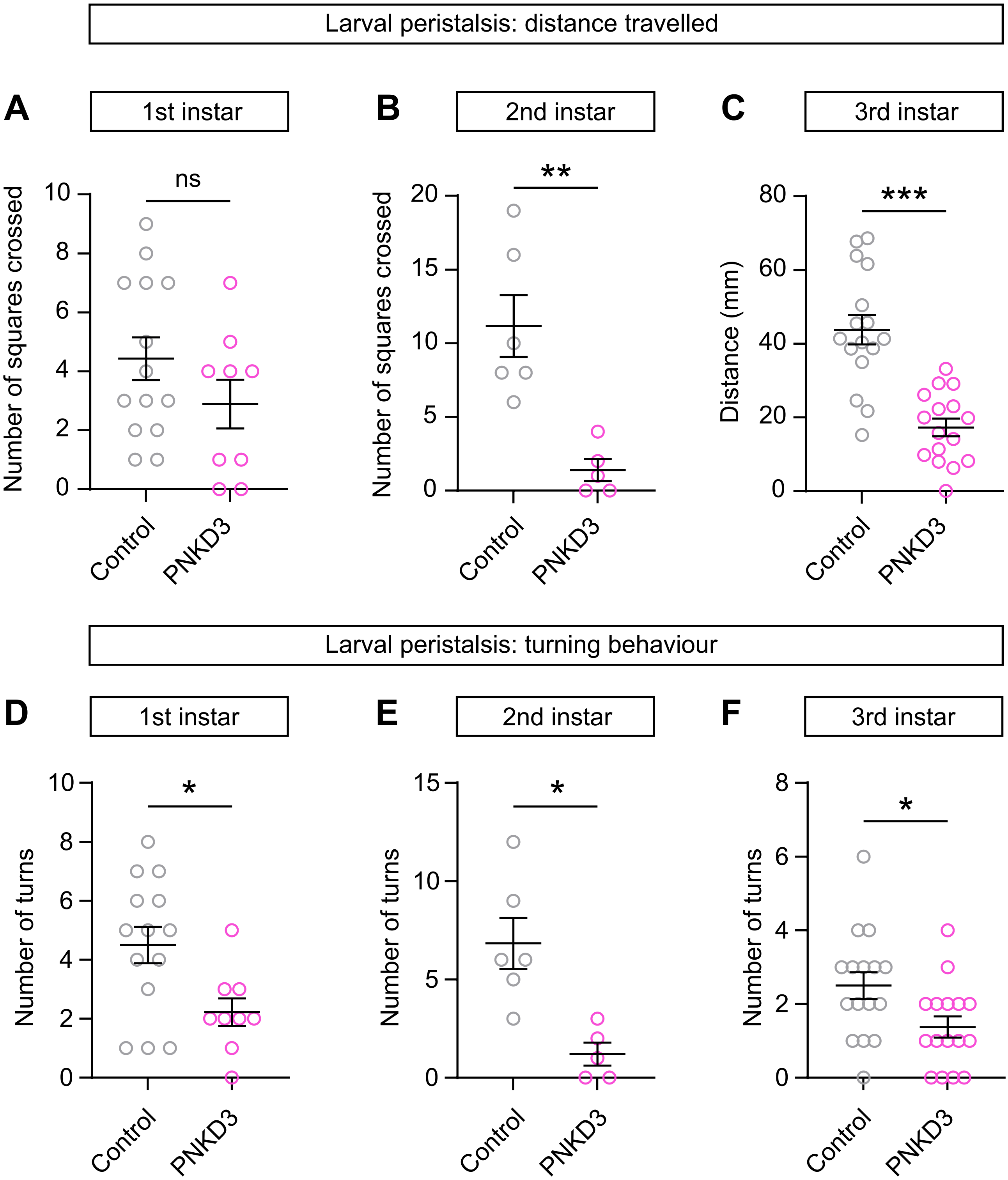

Larval peristalsis: distance travelled
A
1st instar
Number of squares crossed
10
8
6
4
2
0
ns
Control
PNKD3
B
2nd instar
Number of squares crossed
20
15
10
5
0
**
Control
PNKD3
C
3rd instar
Distance (mm)
80
60
40
20
0
***
Control
PNKD3
Larval peristalsis: turning behaviour
D
1st instar
Number of turns
10
8
6
4
2
0
*
Control
PNKD3
E
2nd instar
Number of turns
15
10
5
0
*
Control
PNKD3
F
3rd instar
Number of turns
8
6
4
2
0
*
Control
PNKD3

### FIGURE S3

#### Fig. S3

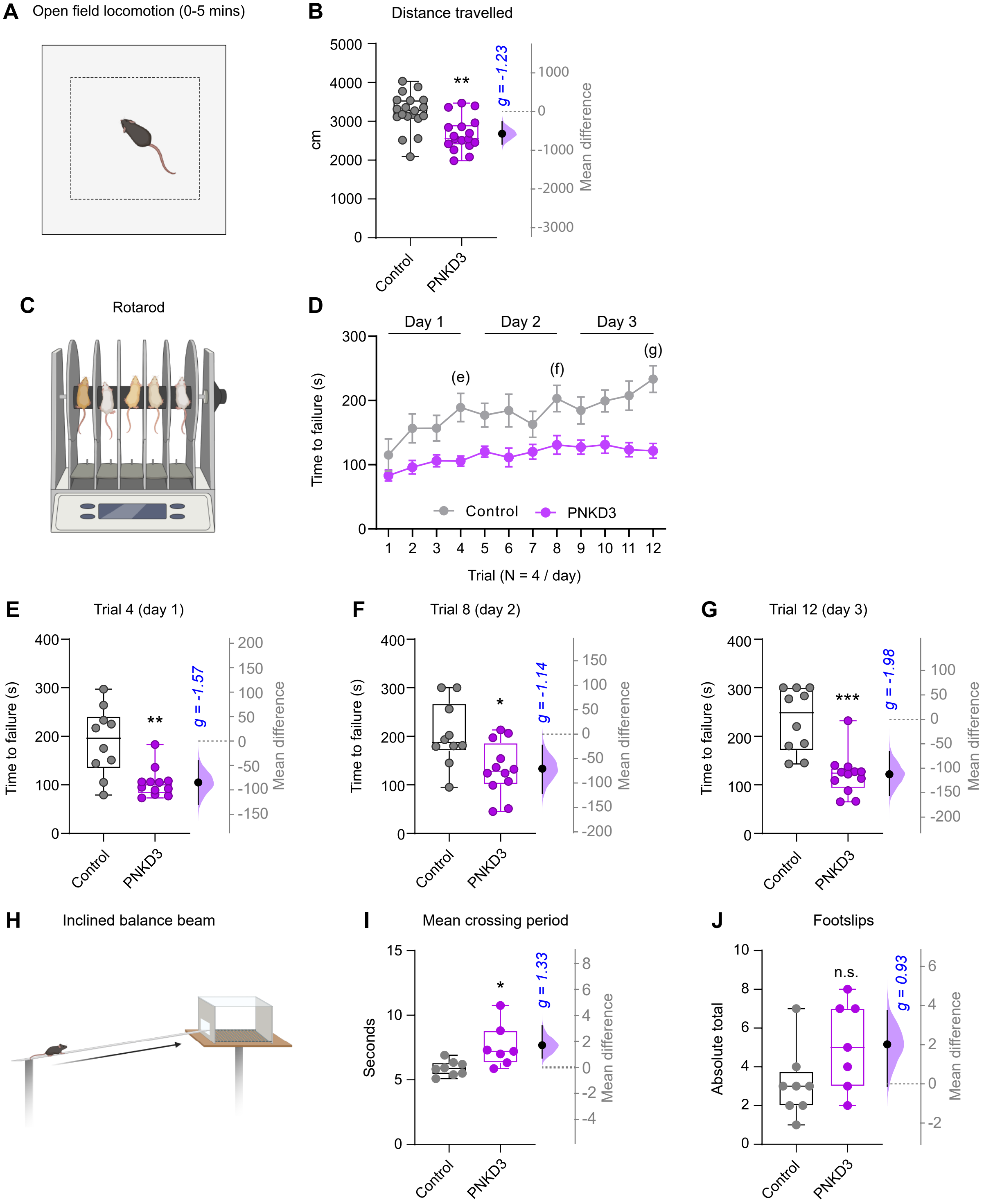


A
Open field locomotion (0-5 mins)

B
Distance travelled
cm
5000
4000
3000
2000
1000
0
**
g = -1.23
1000
0
-1000
-2000
-3000
Mean difference
Control
PNKD3

C
Rotarod

D
Day 1
Day 2
Day 3
Time to failure (s)
300
200
100
0
(e)
(f)
(g)
Control
PNKD3
1 2 3 4 5 6 7 8 9 10 11 12
Trial (N = 4 / day)

E
Trial 4 (day 1)
Time to failure (s)
400
300
200
100
0
**
g = -1.57
200
150
100
50
0
-50
-100
-150
Mean difference
Control
PNKD3

F
Trial 8 (day 2)
Time to failure (s)
400
300
200
100
0
*
g = -1.14
150
100
50
0
-50
-100
-150
-200
Mean difference
Control
PNKD3

G
Trial 12 (day 3)
Time to failure (s)
400
300
200
100
0
***
g = -1.98
100
50
0
-50
-100
-150
-200
Mean difference
Control
PNKD3

H
Inclined balance beam

I
Mean crossing period
Seconds
15
10
5
0
*
g = 1.33
8
6
4
2
0
-2
-4
Mean difference
Control
PNKD3

J
Footslips
Absolute total
10
8
6
4
2
0
n.s.
g = 0.93
6
4
2
0
-2
Mean difference
Control
PNKD3

### FIGURE S4

#### Fig. S4

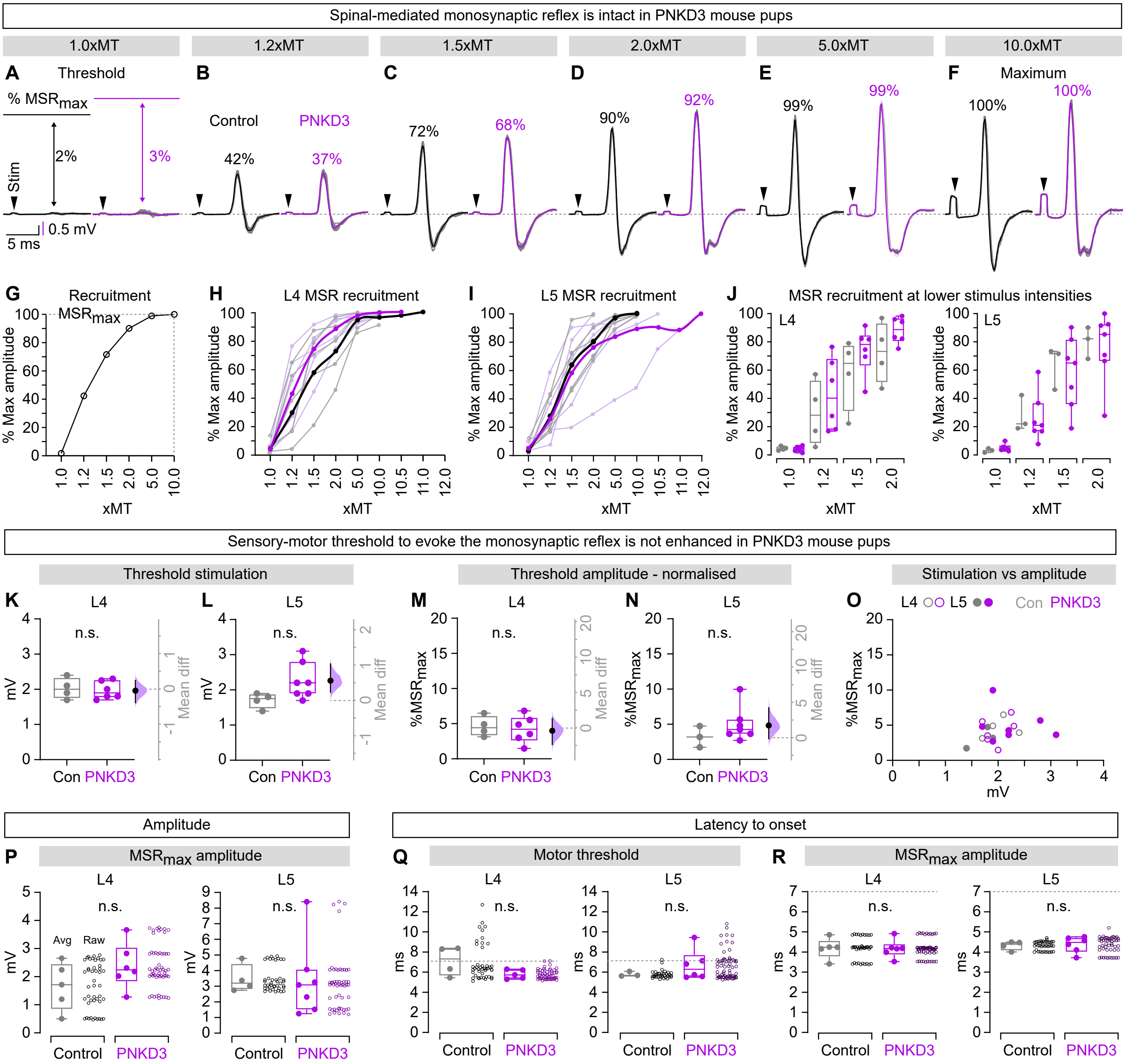


Spinal-mediated monosynaptic reflex is intact in PNKD3 mouse pups
1.0xMT
1.2xMT
1.5xMT
2.0xMT
5.0xMT
10.0xMT
A Threshold
% $MSR_{max}$
Stim
2%
3%
0.5 mV
5 ms
B
Control
PNKD3
42%
37%
C
72%
68%
D
90%
92%
E
99%
99%
F Maximum
100%
100%
G Recruitment
$MSR_{max}$
% Max amplitude
0 20 40 60 80 100
1.0 1.2 1.5 2.0 5.0 10.0
xMT
H L4 MSR recruitment
% Max amplitude
0 20 40 60 80 100
1.0 1.2 1.5 2.0 5.0 10.0 10.5 11.0 12.0
xMT
I L5 MSR recruitment
% Max amplitude
0 20 40 60 80 100
1.0 1.2 1.5 2.0 5.0 10.0 10.5 11.0 12.0
xMT
J MSR recruitment at lower stimulus intensities
L4
% Max amplitude
0 20 40 60 80 100
1.0 1.2 1.5 2.0
xMT
L5
% Max amplitude
0 20 40 60 80 100
1.0 1.2 1.5 2.0
xMT
Sensory-motor threshold to evoke the monosynaptic reflex is not enhanced in PNKD3 mouse pups
Threshold stimulation
K L4
n.s.
mV
0 1 2 3 4
Con PNKD3
Mean diff
-1 0 1
L L5
n.s.
mV
0 1 2 3 4
Con PNKD3
Mean diff
-1 0 1 2
Threshold amplitude - normalised
M L4
n.s.
%$MSR_{max}$
0 5 10 15 20
Con PNKD3
Mean diff
0 5 10 20
N L5
n.s.
%$MSR_{max}$
0 5 10 15 20
Con PNKD3
Mean diff
0 5 10 20
Stimulation vs amplitude
O
L4 L5 Con PNKD3
%$MSR_{max}$
0 5 10 15 20
0 1 2 3 4
mV
Amplitude
P $MSR_{max}$ amplitude
L4
n.s.
Avg Raw
mV
0 1 2 3 4 5
Control PNKD3
L5
n.s.
mV
0 1 2 3 4 5 6 7 8 9
Control PNKD3
Latency to onset
Q Motor threshold
L4
n.s.
ms
0 2 4 6 8 10 12 14
Control PNKD3
L5
n.s.
ms
0 2 4 6 8 10 12 14
Control PNKD3
R $MSR_{max}$ amplitude
L4
n.s.
ms
0 1 2 3 4 5 6 7
Control PNKD3
L5
n.s.
ms
0 1 2 3 4 5 6 7
Control PNKD3

### FIGURE S5

#### Fig. S5

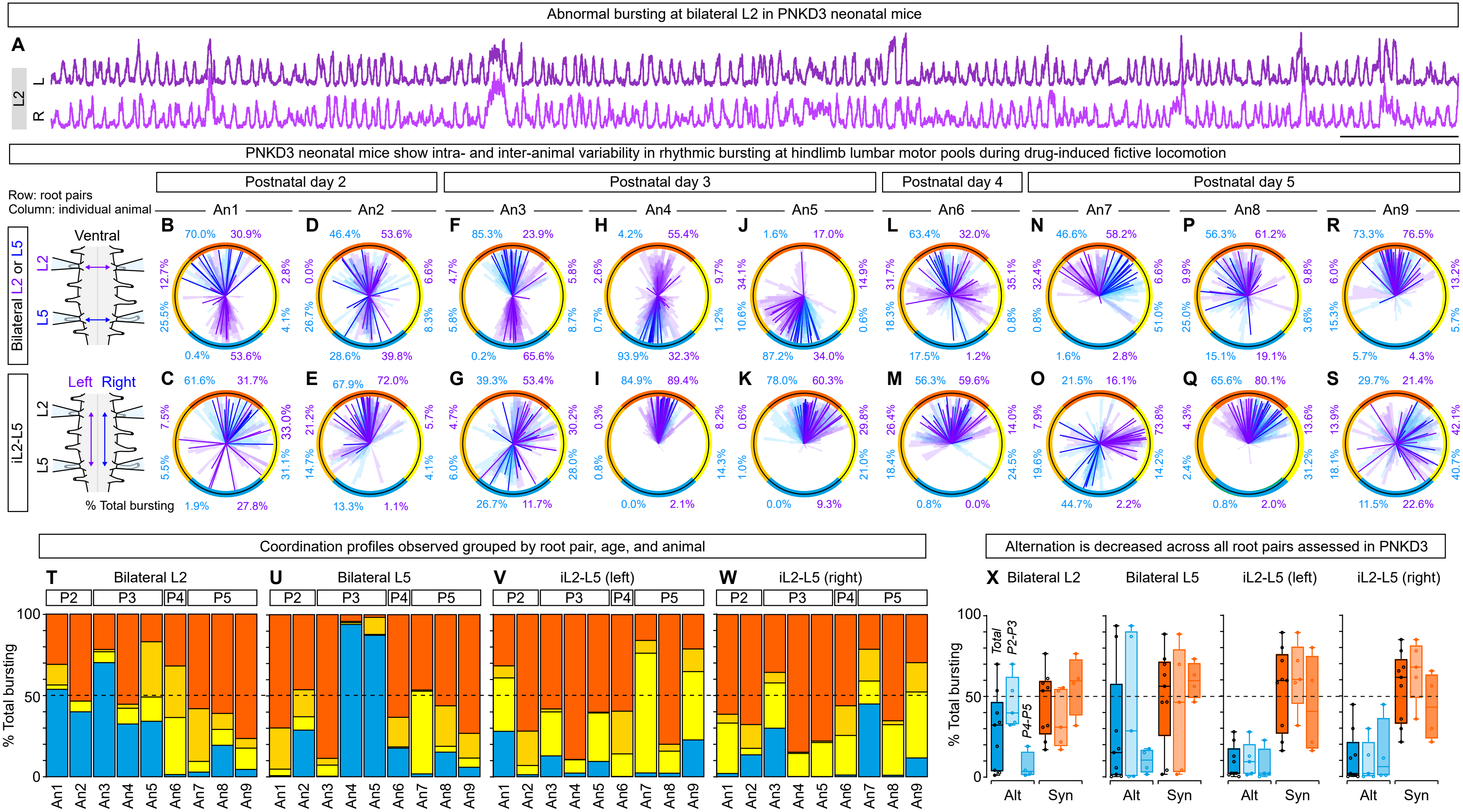


Abnormal bursting at bilateral L2 in PNKD3 neonatal mice
A
L2
L
R
PNKD3 neonatal mice show intra- and inter-animal variability in rhythmic bursting at hindlimb lumbar motor pools during drug-induced fictive locomotion
Row: root pairs
Column: individual animal
Postnatal day 2
Postnatal day 3
Postnatal day 4
Postnatal day 5
An1
An2
An3
An4
An5
An6
An7
An8
An9
Bilateral L2 or L5
Ventral
L2
L5
B
70.0% 30.9%
12.7% 2.8%
25.5% 4.1%
0.4% 53.6%
D
46.4% 53.6%
0.0% 6.6%
26.7% 8.3%
28.6% 39.8%
F
85.3% 23.9%
4.7% 5.8%
5.8% 8.7%
0.2% 65.6%
H
4.2% 55.4%
2.6% 9.7%
0.7% 1.2%
93.9% 32.3%
J
1.6% 17.0%
34.1% 14.9%
10.6% 0.6%
87.2% 34.0%
L
63.4% 32.0%
31.7% 35.1%
18.3% 0.8%
17.5% 1.2%
N
46.6% 58.2%
32.4% 6.6%
0.8% 51.0%
1.6% 2.8%
P
56.3% 61.2%
9.9% 9.8%
25.0% 3.6%
15.1% 19.1%
R
73.3% 76.5%
6.0% 13.2%
15.3% 5.7%
5.7% 4.3%
iL2-L5
Left Right
L2
L5
% Total bursting
C
61.6% 31.7%
7.5% 33.0%
5.5% 31.1%
1.9% 27.8%
E
67.9% 72.0%
21.2% 5.7%
14.7% 4.1%
13.3% 1.1%
G
39.3% 53.4%
4.7% 30.2%
6.0% 28.0%
26.7% 11.7%
I
84.9% 89.4%
0.3% 8.2%
0.8% 14.3%
0.0% 2.1%
K
78.0% 60.3%
0.6% 29.8%
1.0% 21.0%
0.0% 9.3%
M
56.3% 59.6%
26.4% 14.0%
18.4% 24.5%
0.8% 0.0%
O
21.5% 16.1%
7.9% 73.8%
19.6% 14.2%
44.7% 2.2%
Q
65.6% 80.1%
4.3% 13.6%
2.4% 31.2%
0.8% 2.0%
S
29.7% 21.4%
13.9% 42.1%
18.1% 40.7%
11.5% 22.6%
Coordination profiles observed grouped by root pair, age, and animal
% Total bursting
100
50
0
T Bilateral L2
P2 P3 P4 P5
An1 An2 An3 An4 An5 An6 An7 An8 An9
U Bilateral L5
P2 P3 P4 P5
An1 An2 An3 An4 An5 An6 An7 An8 An9
V iL2-L5 (left)
P2 P3 P4 P5
An1 An2 An3 An4 An5 An6 An7 An8 An9
W iL2-L5 (right)
P2 P3 P4 P5
An1 An2 An3 An4 An5 An6 An7 An8 An9
Alternation is decreased across all root pairs assessed in PNKD3
X
% Total bursting
100
50
0
Bilateral L2
Total
P2-P3
P4-P5
Alt Syn
Bilateral L5
Alt Syn
iL2-L5 (left)
Alt Syn
iL2-L5 (right)
Alt Syn

### FIGURE S7

#### Fig. S7

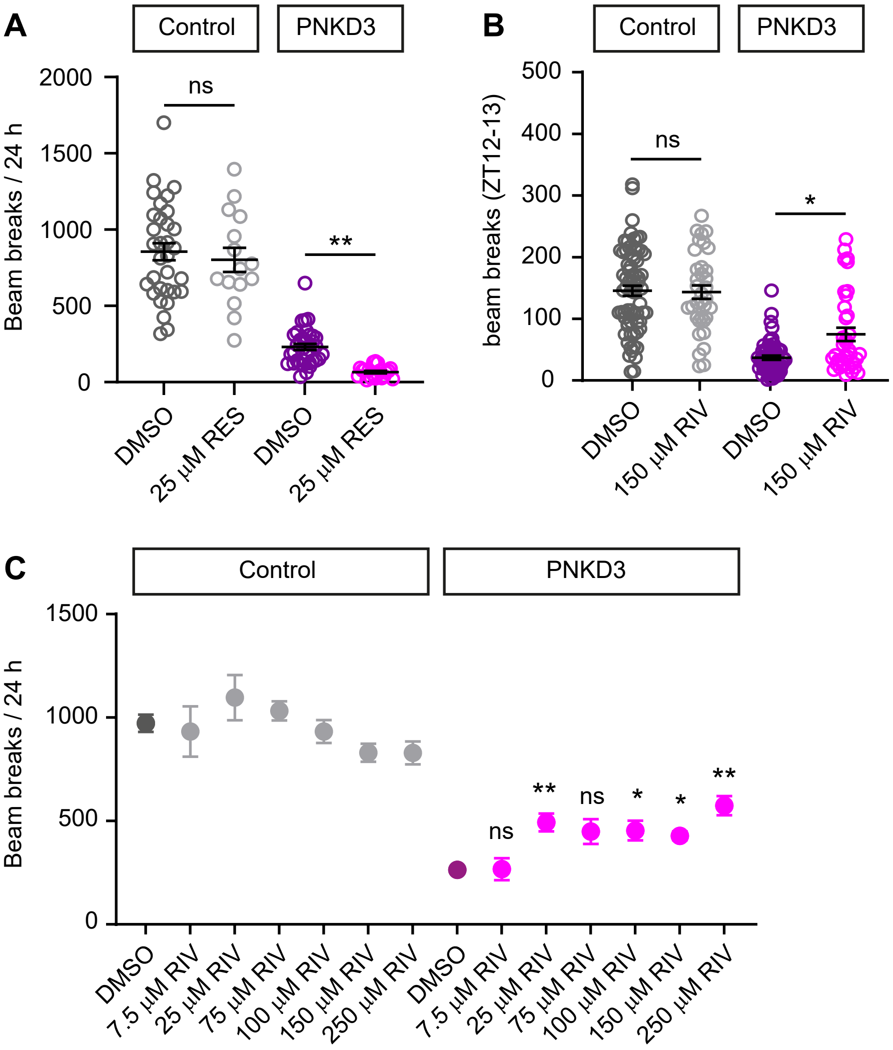

A
Control
PNKD3
Beam breaks / 24 h
2000
1500
1000
500
0
ns
**
DMSO
25 μM RES
DMSO
25 μM RES
B
Control
PNKD3
beam breaks (ZT12-13)
500
400
300
200
100
0
ns
*
DMSO
150 μM RIV
DMSO
150 μM RIV
C
Control
PNKD3
Beam breaks / 24 h
1500
1000
500
0
ns
**
ns
*
*
**
DMSO
7.5 μM RIV
25 μM RIV
75 μM RIV
100 μM RIV
150 μM RIV
250 μM RIV
DMSO
7.5 μM RIV
25 μM RIV
75 μM RIV
100 μM RIV
150 μM RIV
250 μM RIV

### FIGURE S8

#### Fig. S8

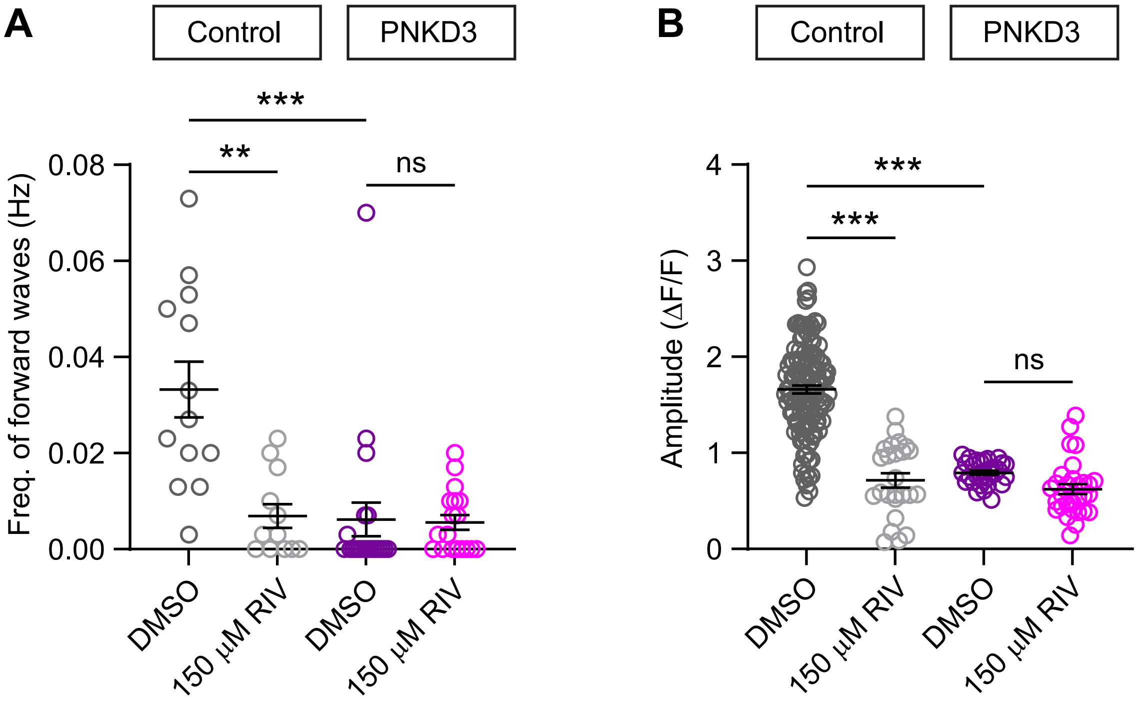


A
Control
PNKD3
***
**
ns
Freq. of forward waves (Hz)
0.08
0.06
0.04
0.02
0.00
DMSO
150 μM RIV
DMSO
150 μM RIV
B
Control
PNKD3
***
***
ns
Amplitude (ΔF/F)
4
3
2
1
0
DMSO
150 μM RIV
DMSO
150 μM RIV

### FIGURE S9

#### Fig. S9

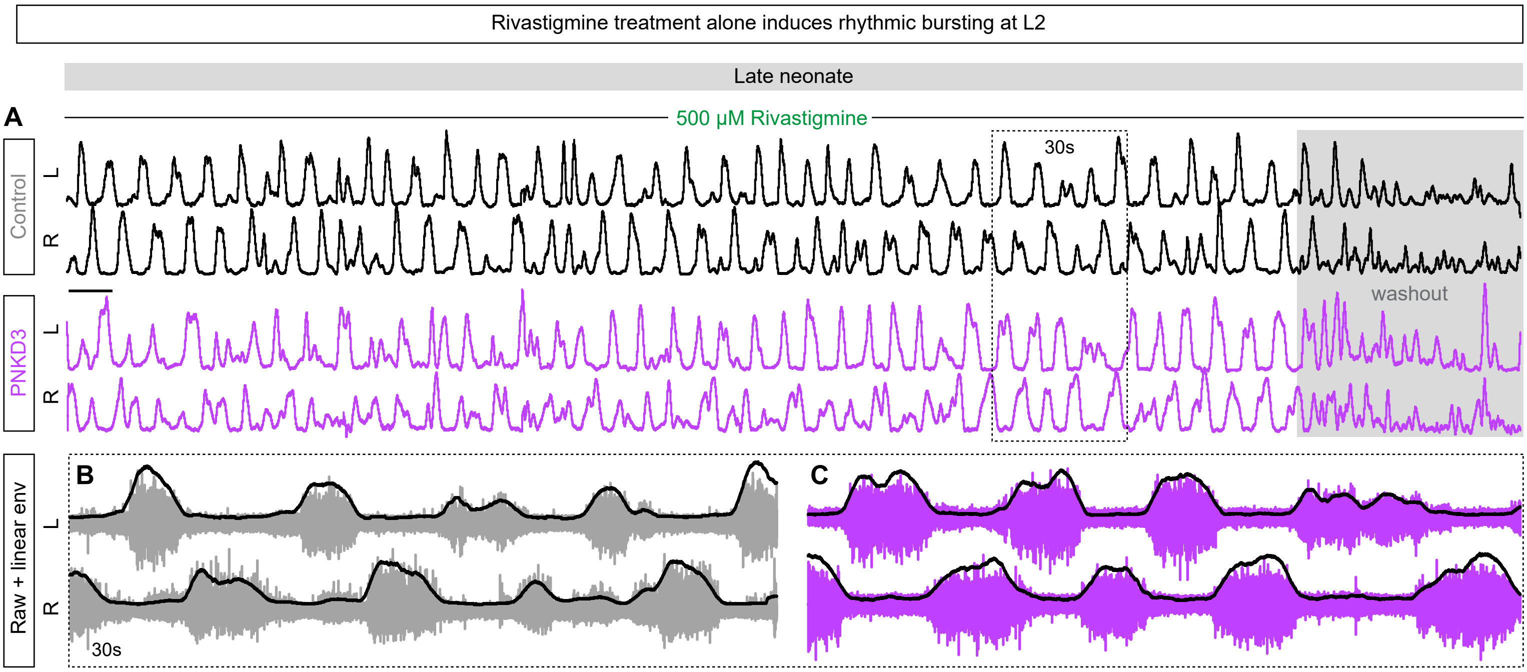

Rivastigmine treatment alone induces rhythmic bursting at L2
Late neonate
A
500 µM Rivastigmine
Control
L
R
30s
washout
PNKD3
L
R
Raw + linear env
L
R
B
30s
C

### FIGURE S10

#### Fig. S10

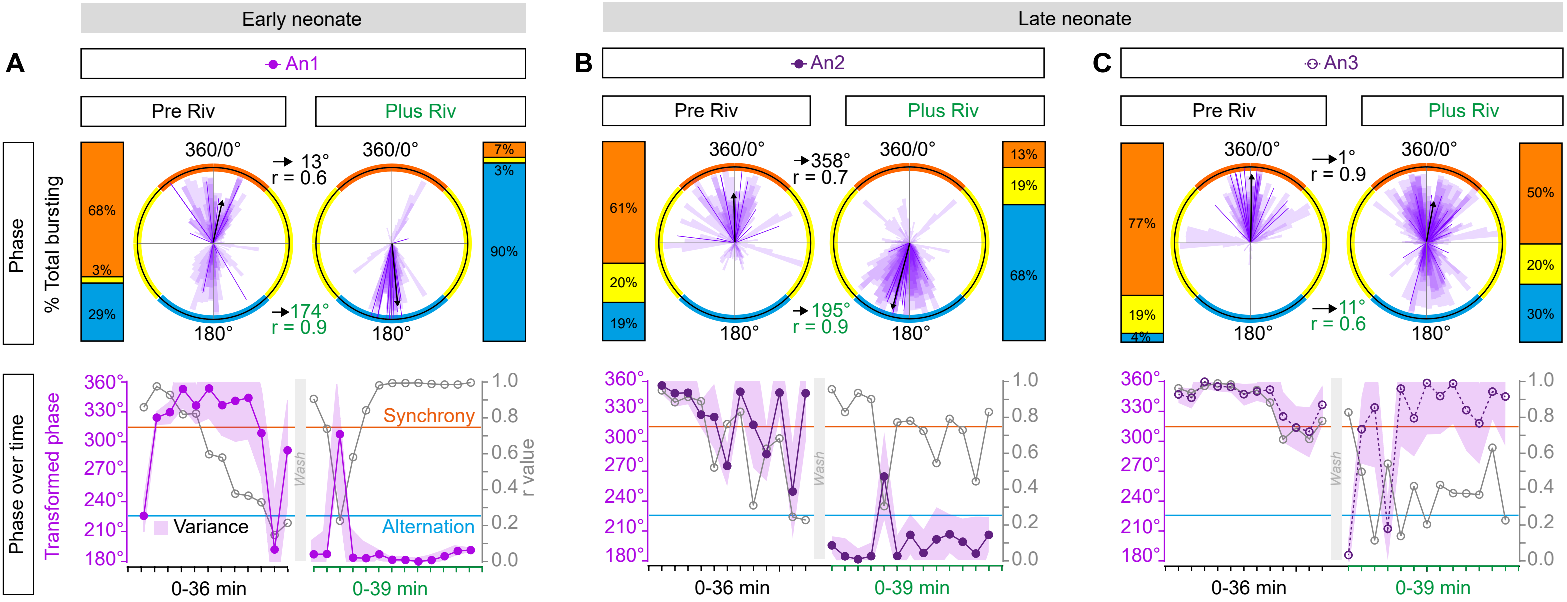

Early neonate
Late neonate
A
An1
Pre Riv
Plus Riv
Phase
% Total bursting
68%
3%
29%
360/0°
180°
→ 13°
r = 0.6
→ 174°
r = 0.9
360/0°
180°
7%
3%
90%
Phase over time
Transformed phase
360°
330°
300°
270°
240°
210°
180°
Variance
Wash
Synchrony
Alternation
1.0
0.8
0.6
0.4
0.2
0.0
r value
0-36 min
0-39 min
B
An2
Pre Riv
Plus Riv
61%
20%
19%
360/0°
180°
→ 358°
r = 0.7
→ 195°
r = 0.9
360/0°
180°
13%
19%
68%
360°
330°
300°
270°
240°
210°
180°
Wash
1.0
0.8
0.6
0.4
0.2
0.0
0-36 min
0-39 min
C
An3
Pre Riv
Plus Riv
77%
19%
4%
360/0°
180°
→ 1°
r = 0.9
→ 11°
r = 0.6
360/0°
180°
50%
20%
30%
360°
330°
300°
270°
240°
210°
180°
Wash
1.0
0.8
0.6
0.4
0.2
0.0
0-36 min
0-39 min

### FIGURE S11

#### Fig. S11

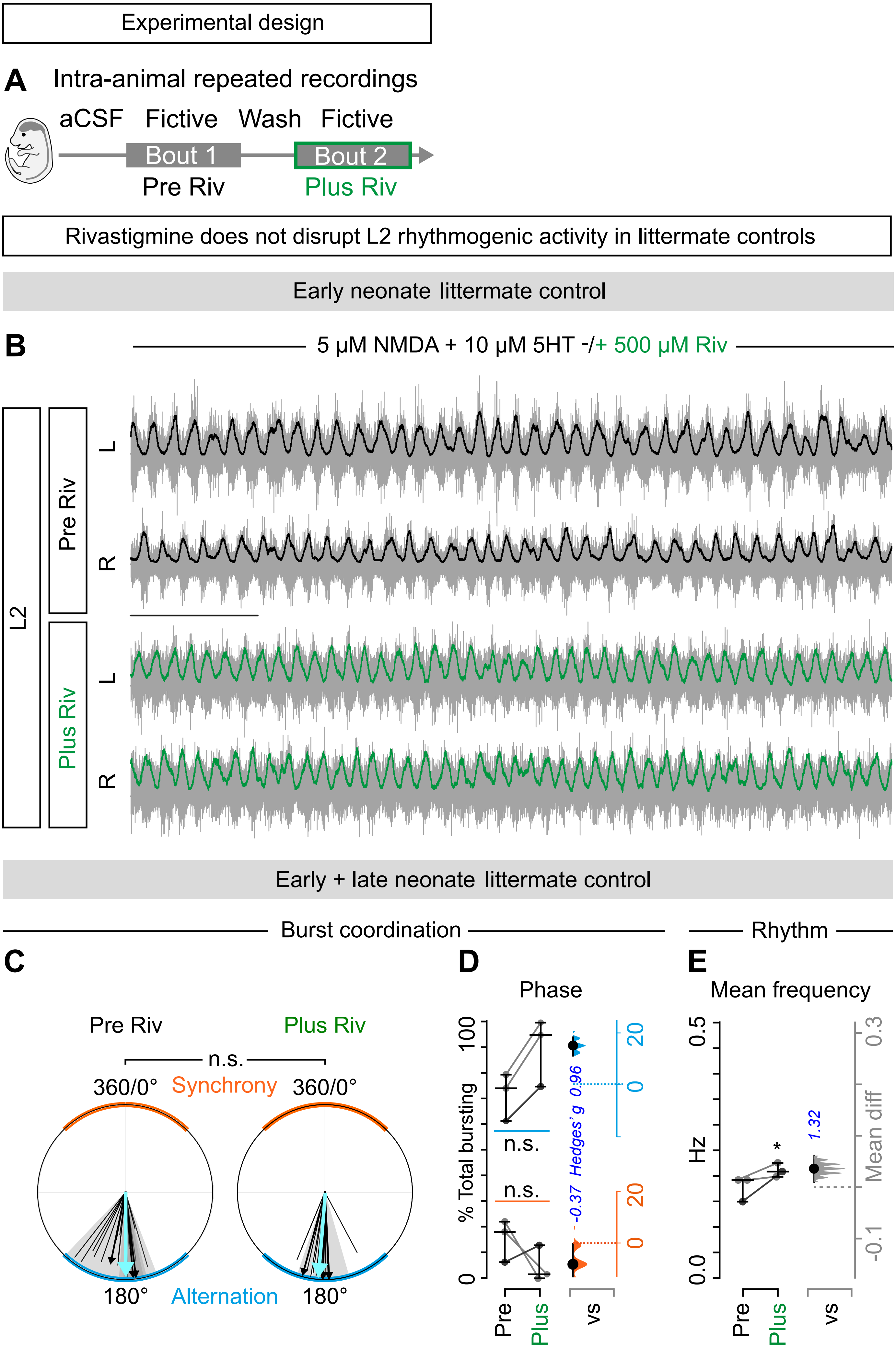

Experimental design
A
Intra-animal repeated recordings
aCSF
Fictive
Wash
Fictive
Bout 1
Bout 2
Pre Riv
Plus Riv
Rivastigmine does not disrupt L2 rhythmogenic activity in littermate controls
Early neonate littermate control
B
5 µM NMDA + 10 µM 5HT -/+ 500 µM Riv
L2
Pre Riv
L
R
Plus Riv
L
R
Early + late neonate littermate control
Burst coordination
C
Pre Riv
Plus Riv
n.s.
360/0°
Synchrony
360/0°
180°
Alternation
180°
D
Phase
% Total bursting
100
0
n.s.
n.s.
Hedges' g 0.96
-0.37
20
0
20
0
Pre
Plus
vs
Rhythm
E
Mean frequency
Hz
0.5
0.0
*
1.32
Mean diff
0.3
-0.1
Pre
Plus
vs

### FIGURE S12

#### Fig. S12

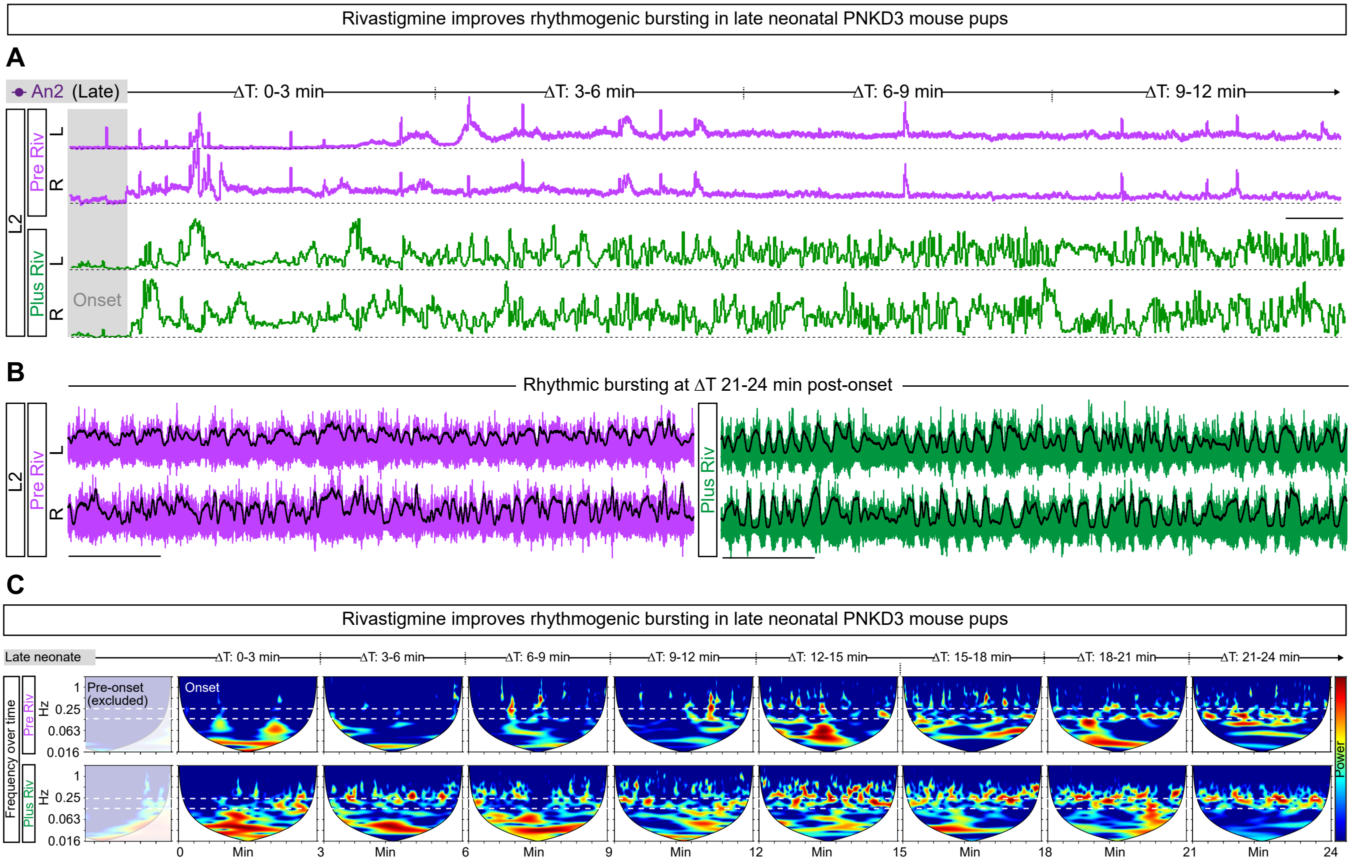

Rivastigmine improves rhythmogenic bursting in late neonatal PNKD3 mouse pups
A
An2 (Late)
ΔT: 0-3 min
ΔT: 3-6 min
ΔT: 6-9 min
ΔT: 9-12 min
L2
Pre Riv
L
R
Plus Riv
L
R
Onset
B
Rhythmic bursting at ΔT 21-24 min post-onset
L2
Pre Riv
L
R
Plus Riv
C
Rivastigmine improves rhythmogenic bursting in late neonatal PNKD3 mouse pups
Late neonate
ΔT: 0-3 min
ΔT: 3-6 min
ΔT: 6-9 min
ΔT: 9-12 min
ΔT: 12-15 min
ΔT: 15-18 min
ΔT: 18-21 min
ΔT: 21-24 min
Frequency over time
Pre Riv
Hz
1
0.25
0.063
0.016
Pre-onset (excluded)
Onset
Plus Riv
Hz
1
0.25
0.063
0.016
0 Min 3 Min 6 Min 9 Min 12 Min 15 Min 18 Min 21 Min 24
Power
