## Supplementary material for "Acetylcholinesterase inhibition restores rhythmic motor circuit activity in animal models of *KCNMA1*-linked dyskinesia": FIGURE S6

### Fig. S6

PNKD3 neonatal mice show different profiles of abnormal spinal motor activity during continuous recordings

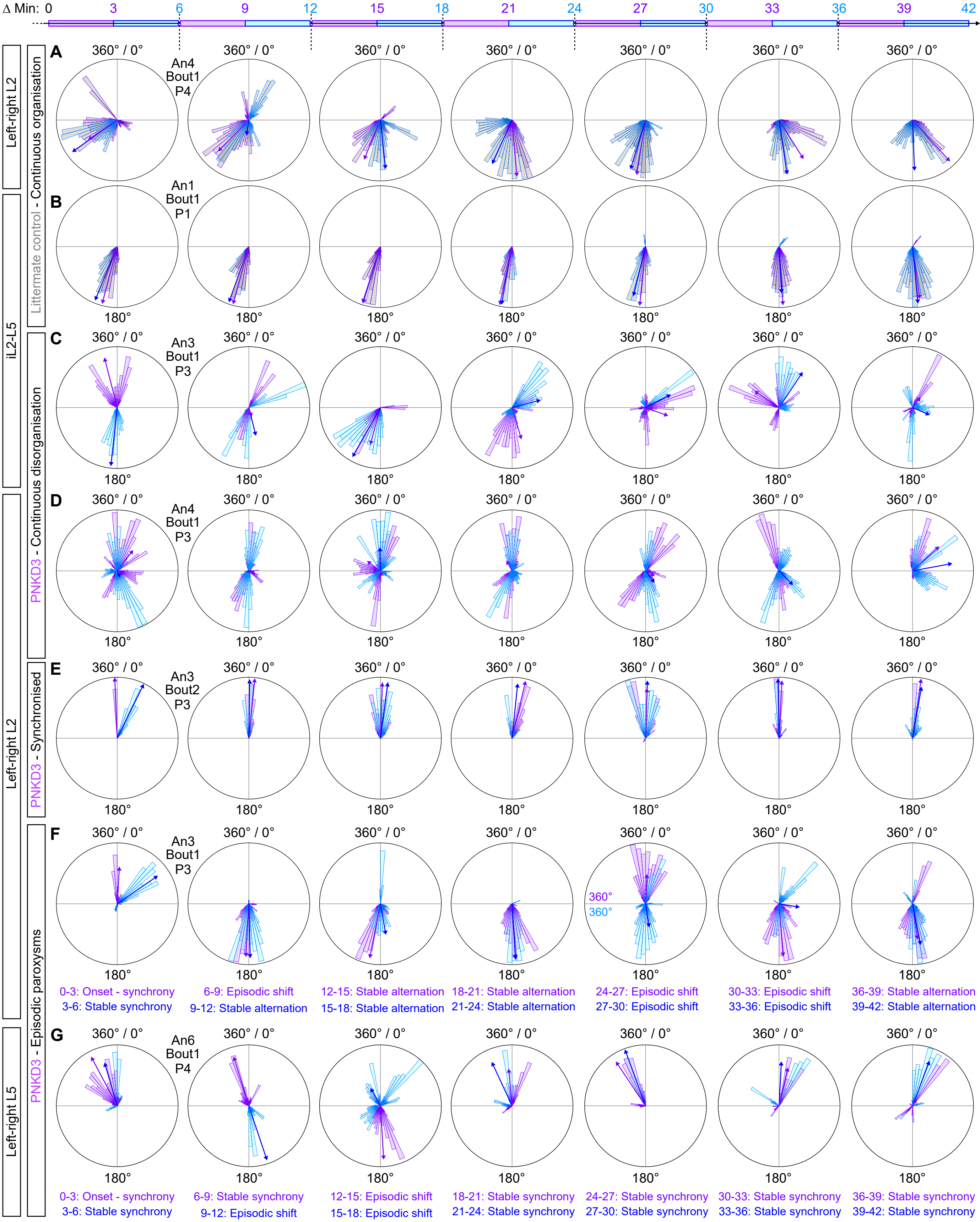
